# LAIR-1 is a negative regulator of virus-specific CD8 T cells during chronic SIV infection

**DOI:** 10.64898/2026.12.27.776946

**Authors:** Sakthivel Govindaraj, Chris Ibegbu, Ashish Arunkumar Sharma, Syed A. Ali, Hemalatha Babu, Raju Subbiah, Deepa K. Machiah, Katheleen Busan-Sahay, Gregory Tharp, Jacob D. Estes, Stephen N Waggoner, Steven E Bosinger, Rafick P. Sekaly, Francois Villinger, Rama Rao Amara, Vijayakumar Velu

## Abstract

Leukocyte-associated Ig-like receptor-1 (LAIR-1) is a transmembrane glycoprotein and an inhibitory receptor expressed on human immune cells. However, the role of LAIR-1 on simian immunodeficiency virus (SIV) infection is not known. Here, we examined the expression and function of LAIR-1 on SIV-specific CD8+ T cells. Following SIV infection, LAIR-1 was expressed on most SIV-specific CD8 T cells, with the highest expression levels on effector memory SIV-specific CD8+ T cells. The functional ligands for LAIR-1, collagen and C1q were elevated during chronic SIV infection. Transcriptionally, these LAIR-1+ CD8+ T cells exhibited a unique profile characterized by reduced TCR signaling, cell cycling, and cell metabolism pathways. The expression of LAIR-1 on SIV-specific CD8 T cells correlated positively with plasma viral RNA levels during chronic infection. *In vivo* administration of LAIR-1 Fc that blocked the interaction of this inhibitory receptor with its ligands (Collagens/C1q), enhanced functional CD8 T-cell responses during chronic SIV infection. These results demonstrate that LAIR-1-expressing SIV-specific CD8+ T cells display functional impairment and that blockade of LAIR-1 can reinvigorate CD8+ T cell function during chronic SIV infection. These observations highlight the therapeutic potential of *in vivo* blockade of LAIR-1 for HIV cure strategies.

## Introduction

A highly complex network of positive and negative signals from the co-stimulatory and inhibitory receptors regulates the outcome of virus-specific T-cell responses during acute and chronic viral infections (1–4). The biological need for the simultaneous expression of activation and inhibitory molecules on virus-specific CD8+ T cells reflects a need to balance potent antiviral cytotoxicity with prevention of bystander tissue damage. These receptors can contribute to T cell exhaustion that preserves antiviral specificities but prevents immunopathology (2, 5).

CD8+ T cells are vital for restraint of virus replication during chronic infections with HIV and SIV (6–8). Effective antiviral CD8+ T cells possess several functional properties, including the ability to produce different cytokines, cytotoxic potential, high proliferative potential, and low susceptibility to apoptosis (9–11). Nevertheless, virus-specific CD8+ T cells display heightened levels of multiple inhibitory receptors that drive T cell functional exhaustion, thereby limiting damage from chronic inflammation but also hampering T cell control of virus replication (12–15). The expression of these inhibitory receptors correlates strongly with both HIV viral loads and T cell functional impairment (13, 16).

Leukocyte-associated Ig-like receptor-1 (LAIR-1) is a type I transmembrane glycoprotein containing two Immunoreceptor Tyrosine-based Inhibitory motifs (ITIM) that facilitate inhibition of signaling from the T cell receptor or other immunoreceptors to repress immune cell function (17). LAIR-1 putatively exerts these inhibitory effects through the recruitment of Csk and phosphatases such as SHIP, SHP-1, or SHP-2 (18). LAIR-1 functions as an inhibitory pattern recognition receptor through recognition of a common structural pattern present in collagen and collagen domain-containing proteins (19, 20). The complement protein C1q can also engage LAIR-1 to inhibit dendritic cell function (21). The activity of LAIR-1 has been studied across multiple cell types in various cancer models (22, 23). LAIR-1 expression is increased on CD8+ T cells in patients with chronic hepatitis B virus infection (24). Additionally, LAIR-1 expression on cytotoxic CD8+ T cells is associated with hepatitis C-mediated liver cirrhosis (25). Blocking LAIR-1 interaction with collagen alters immune cell function within the tumor microenvironment (23, 26, 27). However, the significance of this LAIR-1 has not been studied in the context of chronic lentivirus infection, in particular during chronic SIV infection.

In this study, we investigated the dynamics of LAIR-1 expression on total and SIV Gag-specific CD8+ T cells in the blood following pathogenic SIVmac251 infection. We performed *in vitro* and *in vivo* experiments evaluating the effects of LAIR-1 blockade on proliferation and function of SIV-specific CD8+ T cells during chronic infection. Our results suggest that LAIR-1 blockade can bolster SIV-specific CD8+ T cell function during chronic infection and represents a promising therapeutic approach for HIV cure strategy.

## Results

### LAIR-1 expression is elevated on SIV Gag-specific CD8+ T cells following pathogenic SIV infection

We first characterized LAIR-1 expression on total circulating CD4+ and CD8+ T cells in SIV naïve macaques. LAIR-1 expression was significantly higher on total CD8+ T cells compared to total CD4+ T cells **(Figure 1A)**. In SIV naïve animals, LAIR-1 expression was predominantly restricted to cells with a memory phenotype (CD95+) compared to CD95-CD28+ naïve cells **(Figure 1B, C)**. Within the memory cell compartment, effector memory (CD95+CD28-) CD8+ T cells exhibited a higher level of LAIR-1 expression relative to central memory (CD95+CD28+) CD8+ T cells **(Figure 1B, C)**.

**Figure 1.**
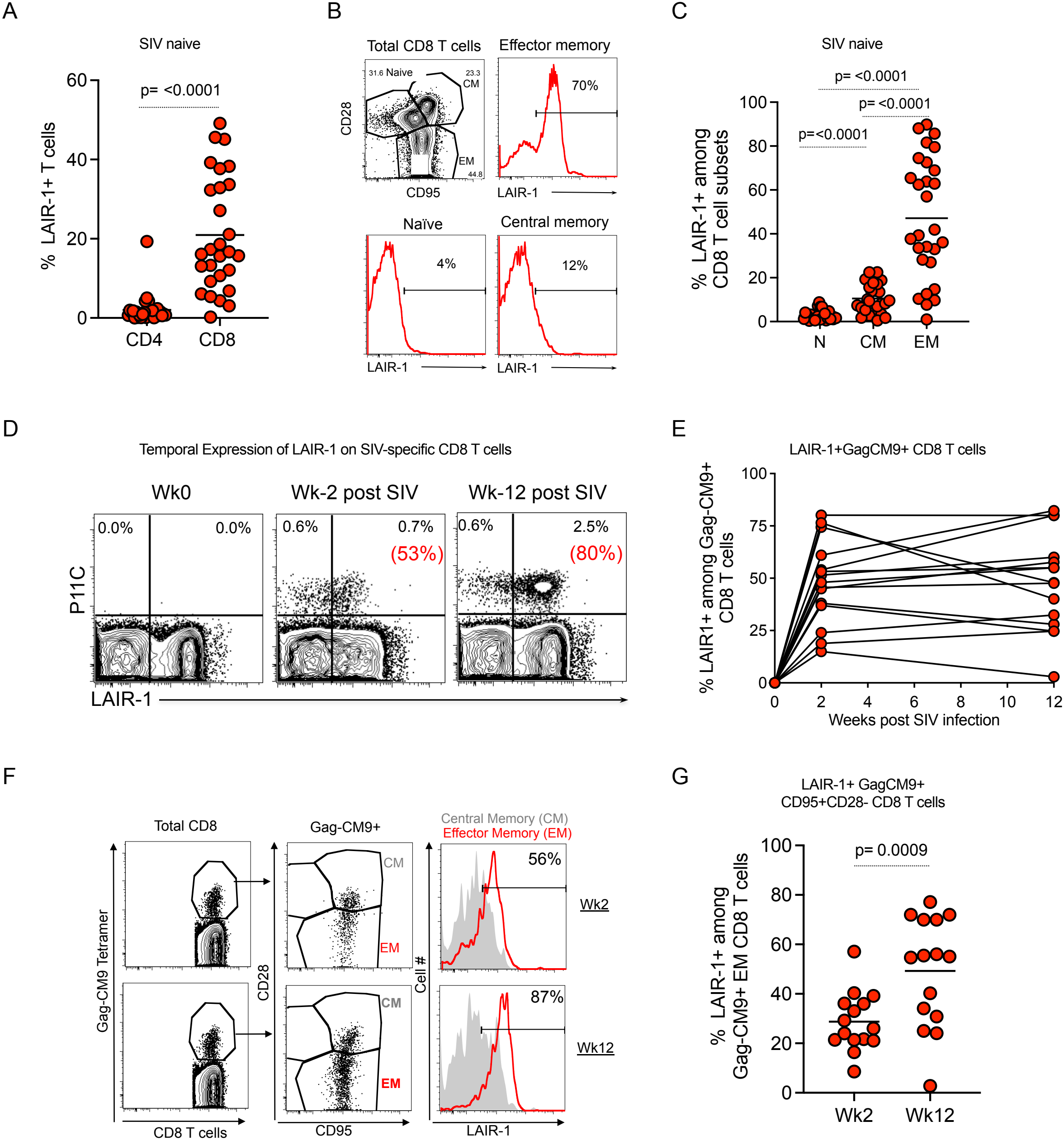
LAIR-1 expression is elevated on SIV Gag-specific CD8+ T cells during chronic SIV infection: **(A-C)** LAIR-1 expression on (**A**) total CD4+ and CD8+ T cells and on (**B-C**) subsets of naïve (N), central memory (CM), or effector memory (EM) CD8+ T cells from the blood of uninfected animals. **(D)** Representative and (**E**) temporal patterns of LAIR-1 expression on GagCM9-tetramer-reactive, SIV-specific CD8+ T cells at week 0, week 2, and week 12 post-SIV infection. In **D**, quadrant proportions shown are in black, while proportions of LAIR-1+ among tetramer-reactive T cells are shown in red. **(F)** Representative assessment of LAIR-1 expression on SIV-specific central (gray) and effector (red) memory CD8+ T cells at various times post-infection. **(G)** LAIR-1 expression on SIV-specific effector memory CD8+ T cells. Statistical significance of differences determined by (**A, G**) paired/unpaired Student’s t-test or (**C**) repeated measures ANOVA.

After SIV infection, LAIR-1 expression was apparent on the majority of circulating SIV-specific (GagCM9 tetramer+) CD8+ T cells (**Figure 1D, E**). Similar to naïve animals, LAIR-1 expression was higher on effector memory relative to central memory SIV-specific CD8+ T cells at both 2 and 12-week time points **(Figure 1F)**. Moreover, the proportion of LAIR-1+ effector memory SIV-specific CD8+ T cells increased between acute and chronic infection (Figure 1G). Collectively, these findings suggest that virus-specific CD8+ T cells exhibit elevated LAIR-1 expression during chronic SIV infection.

### LAIR-1-expressing SIV-specific CD8+ T cells exhibit diminished cytokine production, proliferative capacity, and are positively associated with plasma viremia

We next assessed the functional capacity of LAIR-1+ SIV-specific CD8+ T cells by measuring their ability to produce cytokines such as IFN-γ, TNF-α, and IL-2 upon stimulation with the SIV Gag peptide pool. The frequency of SIV-specific CD8+ T cells producing IFN-γ, TNF-α, and IL-2 was reduced in LAIR-1+ CD8+ T cells compared to LAIR-1- CD8 T cells **(Figure 2A, B)**. Additionally, we confirmed that LAIR-1+ CD8+ T cells exhibited reduced capacities to make IFN-γ, TNF-α, and IL-2 upon stimulation with Staphylococcus enterotoxin B (SEB) **(Supplemental Figure 1)**. LAIR-1-expressing CD8+ T cells exhibited lower expression of Ki67 and CD28 (**Figure 2,C-D**). Similar reductions in the expression of Ki67, CD28, and the follicular homing marker CXCR5 were observed on LAIR-1+ Gag-CM9+ SIV-specific CD8+ T cells in comparison to LAIR-1neg counterparts **(Figure 2 E-G)**.

**Figure 2.**
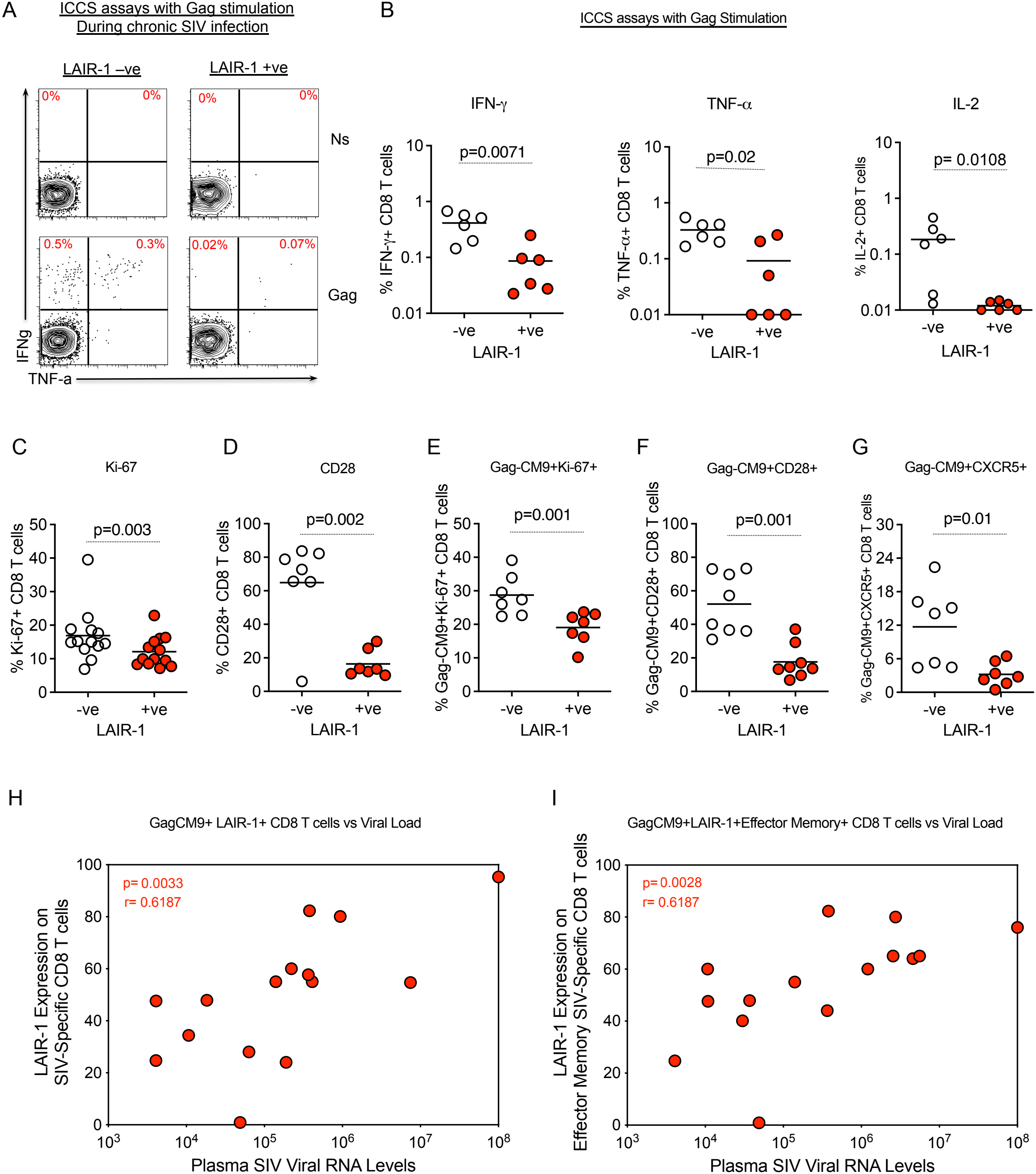
LAIR-1-expressing SIV-specific CD8 T cells exhibit reduced cytokine production and are positively associated with chronic viremia: **(A)** Representative and **(B)** mean expression of TNF-α, IFN-γ, or IL-2 co-expression by Gag-responsive LAIR-1+ and LAIR-1neg CD8+ T cells derived from the blood of animals at week 12 of infection. **(C)** Ki67+ or **(D)** CD28+ expression on LAIR-1+ and LAIR-1- CD8+ T cells during chronic infection. **(E)** Ki67+, **(F)** CD28+, or **(G)** CXCR5+ on LAIR-1+ and LAIR-neg GagCM9+ CD8+ T cells during chronic infection. Spearman correlation analysis between **(H)** LAIR-1+ GagCM9+ CD8+ T cells or **(I)** LAIR-1+ CD28- GagCM9+ CD8+ T cells and week 12 plasma viral load. Statistical significance of differences in panels B-G determined by paired/unpaired Student’s t-test.

To examine the relationship between LAIR-1 expression on SIV-specific CD8+ T cells and plasma viremia during chronic infection, we conducted correlation analyses. Notably, LAIR-1-expressing Gag-CM9+ CD8+ T cells were positively associated with plasma viral load at week 12 of chronic SIV infection **(Figure 2H)**. Likewise, LAIR-1 expression on effector memory SIV-specific CD8+ T cells was positively correlated with plasma viral load at week 12 post-SIV infection **(Figure 2I)**. Overall, these data suggest that LAIR-1-expressing virus-specific CD8+ T cells exhibit impaired cytokine production and reduced proliferative capacity during chronic SIV infection, which positively correlated with plasma viremia during chronic SIV infection.

### Colocalization of LAIR-1+ cells and elevated collagen in the lymph nodes during chronic SIV infection

Studies have shown that collagens are functional, high-affinity ligands for LAIR-1(19). Hence, we next investigated the distribution of LAIR-1 and its ligand collagen in the lymph node (LN) tissues of SIV-naïve and chronically SIV-infected macaques. We performed immunohistochemistry (IHC) quantification of LAIR-1 and Collagen-I in LNs. LAIR-1 expression was increased in chronically SIV-infected macaques compared to the SIV-naïve animals **(Figure 3A)**. Similarly, collagen expression was also elevated in chronically SIV-infected animals compared to the uninfected macaques **(Figure 3B)**. *In situ* immunofluorescence staining in LN tissues from infected animals revealed that LAIR-1+ cells are present in regions with high expression of CD3+ T cells and elevated collagen-I deposition, and many LAIR-1+ cells are CD3+ and are found in close proximity to CD3+ T cells **(Figure 3C)**. Overall, these data suggest a potential association between enhanced LAIR-1 expression and heightened collagen deposition in the LNs during chronic infection.

**Figure 3.**
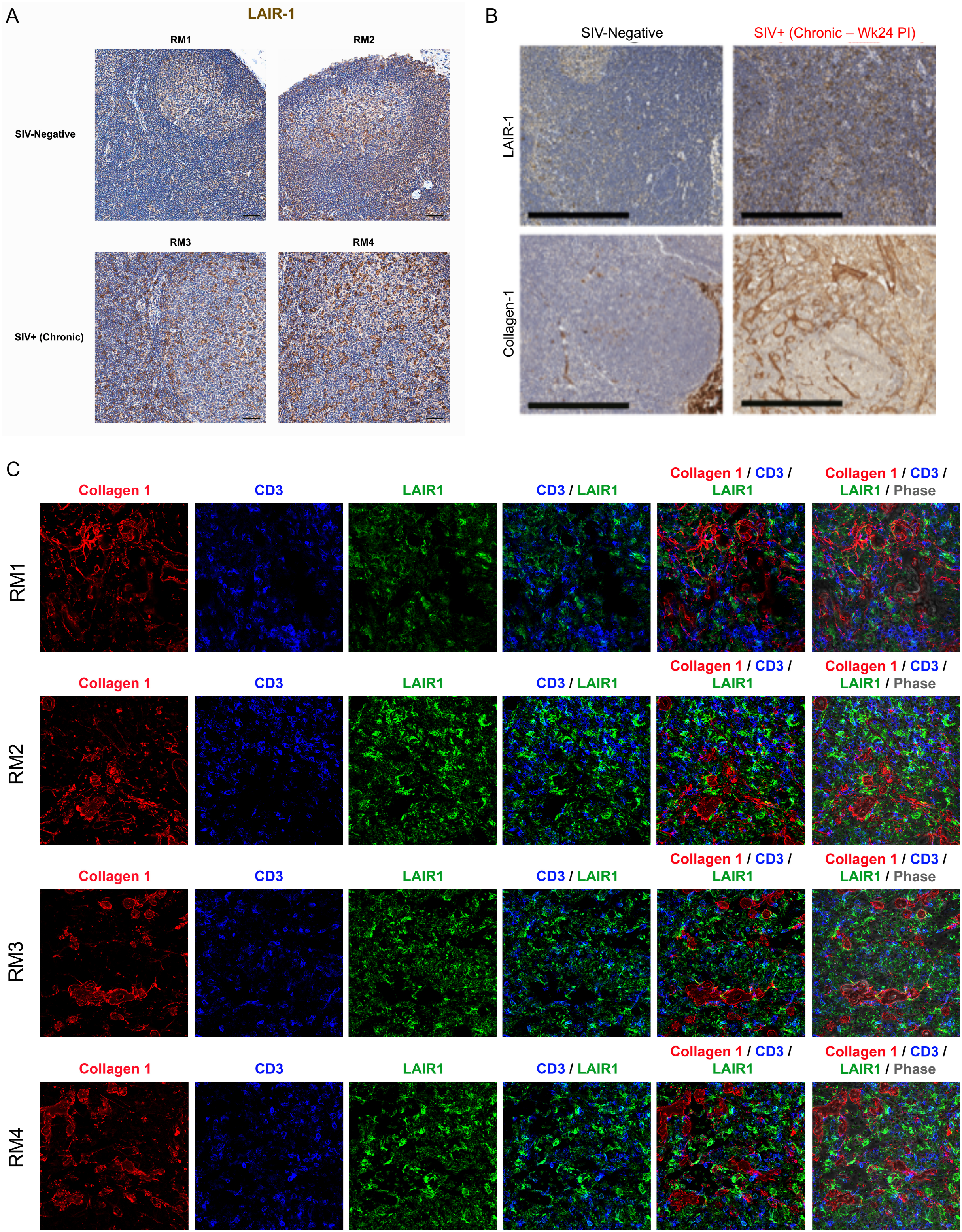
Colocalization of LAIR-1+ T cells and elevated collagen levels in lymph nodes during chronic SIV infection: **(A)** Immunohistochemistry analysis shows LAIR-1 expression in SIV-naïve (n=2) and chronically SIV-infected (n=2) animals. **(B)** Comparison of LAIR-1 and collagen expression in SIV naïve and chronically SIV-infected animals. **(C)** immunofluorescence images demonstrate the colocalization of LAIR-1 (Green) with collagen 1 (Red), and CD3+ T cells (Blue) (n=4) in the lymph nodes of chronically SIV-infected macaques.

### LAIR-1 ligand complement componant C1q is highly elevated in myeloid cells during chronic SIV infection and C1q expression is associated with immune impairment

The Complement component 1q (C1q) a component of complement system that interacts with LAIR-1 via it’s collagen like domains and C1q is demonstrated as a functional ligand for LAIR-1(21). It has been shown that LAIR-1 intraction with C1q limits monocyte, monocyte derived dendritic cells and T cell activation(21, 28). While ligand collagen deposition is predominantly observed in lymphoid tissues during chronic SIV infection, the C1q represents a soluble and cell-associated ligand in the peripheral blood(29). Hence, we characterized C1q expression on various immune cell subsets in SIV naïve macaques blood. C1q expression was significantly higher on myeloid subsets compared to adaptive immune subsets and within the myeloid subsets the Plasmacytoid dendritic cells expressed higher levels **(Supplemental Figure 2)**. After SIV infection, C1q expression was apparent on the majority of myeloid subsets and significantly upregulated on non classical monocytes, macrophages, myeloid derived supressor cells **(Figure 4A, B).** including T cells. We then looked at to see what happens to when C1q expression on these cells, the C1q+ nonclassical monocytes express less activation molecule CD86 compared to C1q- monocytes **(Figure 4C)**. Next we compared the C1q expression levels with the function of CD8 T cells. The C1q expression in nonclassical monocytes and PMN-MDSCs correlate negatively with proliferating total CD8 T cells and SIV-specific GagCM9+ CD8 T cells and effector memory CD8 T cells. In contrast, the positive correlations between C1q+ pDCs and PMN-MDSCs with LAIR-1+ CD8 T cells, which suggest a potential association between C1q-expressing dendritic cells and LAIR-1 expression on proliferating and SIV-specific CD8 T cells **(Figure D-H)**. Collectively, these findings demonstrate the possibility that C1q: LAIR-1 interactions contribute to the regulation of total and SIV-specific CD8 T-cell responses during chronic SIV infection.

**Figure 4.**
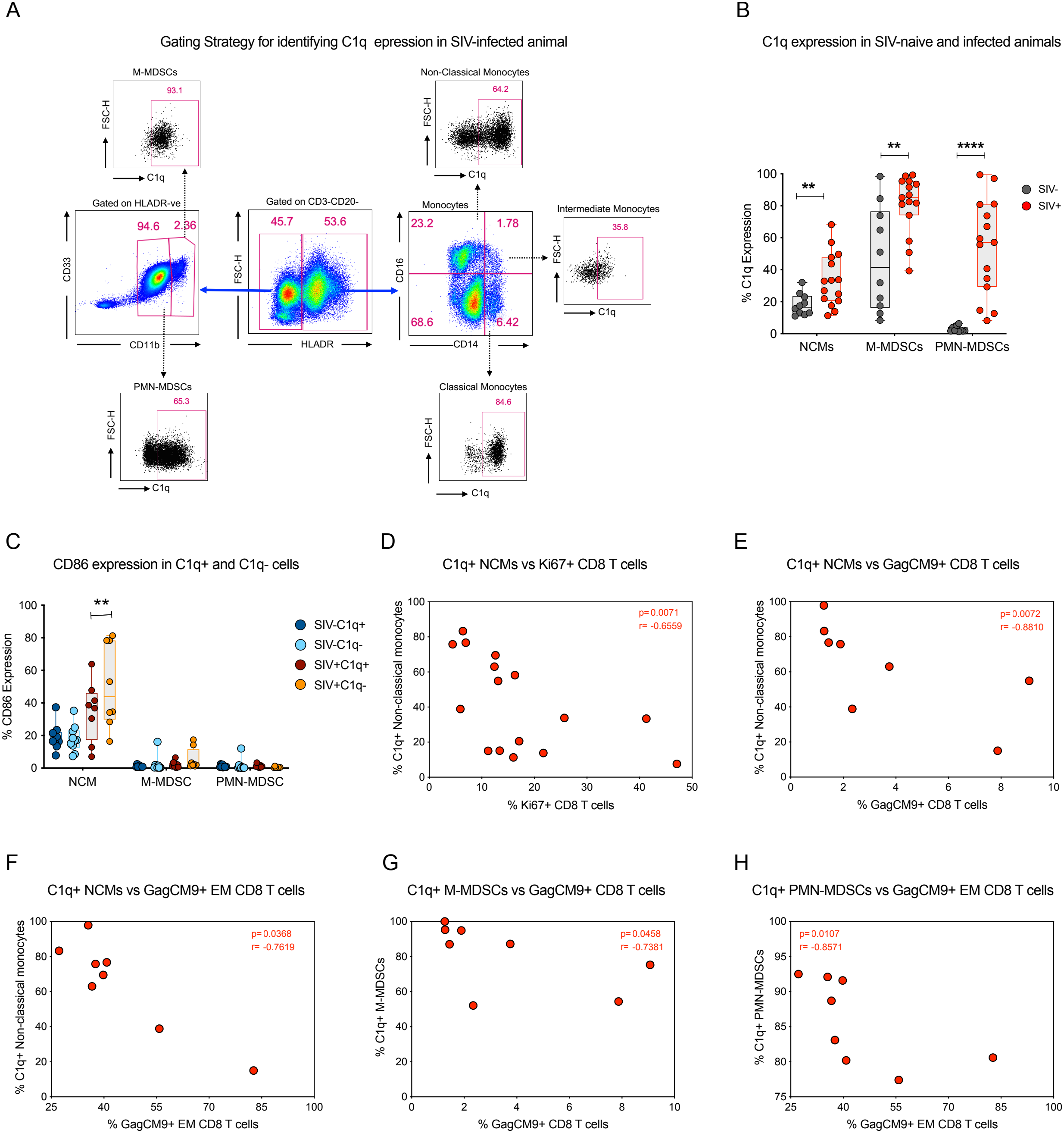
C1q expression is elevated during chronic SIV infection and is associated with immune impairment: **(A)** Gating strategy for identifying C1q expression in SIV-infected macaques. **(B)** Box plot shows the C1q expression in non-classical monocytes, momonuclear myeloid-derived suppressor cells (M-MDSCs), polymorphonuclear myeloid-derived suppressor cells (PMN-MDSCS) in the blood of SIV-naïve and infected macaque. **(C)** CD86 expression in C1q+ and C1q- cells from the blood of SIV-naïve and infected macaque blood. Spearman correlation analysis between **(D)** Ki67+ CD8 T cells and C1q+ non-classical monocytes. **(E)** GagCM9+ CD8 T cells and C1q+ non-classical monocytes. **(F)** GagCM9+ effector memory CD8 T cells and C1q+ non-classical monocytes. **(G)** GagCM9+ CD8 T cells and C1q+ M-MDSCs. **(H)** GagCM9+ effector memory CD8 T cells and C1q+ PMN-MDSCs. Statistical significance of differences determined by (**B, C**) paired/unpaired Student’s t-test.

### LAIR-1+ CD8+ T cells display reduced cell cycling and cell metabolism signaling during chronic SIV infection

To elucidate mechanistic differences between the LAIR-1+ and LAIR-1- CD8+ T cells during chronic SIV infection, we performed RNA sequencing analysis on sorted LAIR-1+ and LAIR-1- CD8+ T cells from peripheral blood during pre (SIV naïve) and post (12 weeks) SIV infection. Principal component analysis (PCA) of the whole-genome expression data showed that LAIR-1+ and LAIR-1- CD8+ T cells revealed that the primary principal component (i.e., PC1) accounted for 42.4% of variability and was driven by the presence or absence of LAIR-1 protein on the surface of sorted subsets regardless of the time point (pre- or 12-week post-infection) **(Figure 5A)**. When we included one outlier animal in the PCA analysis, primary principal component (i.e. PC1), accounted for 46.3% of variability and was driven by the presence or absence of LAIR-1 protein on the surface of sorted subsets regardless of the time point (pre- or 12-week post-infection) **(Supplemental Figure 3A)**. To characterize the impact of SIV infection on LAIR-1 subsets, we performed differential gene expression analyses comparing the pre-infection and 12-week post-SIV infection timepoints within the LAIR-1+ and LAIR-1- groups separately. Within the LAIR-1+ subset, 478 genes were differentially expressed (DEGs, p-value < 0.05) between the two timepoints, 179 genes upregulated while 299 genes were downregulated at 12 weeks post-infection relative to baseline (pre-infection) **(Figure 5B, Supplemental Table 1)**. The LAIR-1- subset showed 611 DEGs (p<0.05), with 320 genes were upregulated and 291 at 12 weeks post-infection compared to pre-infection **(Figure 5B, Supplemental Table 2)**. Interestingly, there was a minimal overlap between the up and downregulated genes pre- and 12 weeks post-SIV infection, with only 19 and 55 genes (respectively) commonly differentially expressed in both LAIR-1+ and LAIR-1 groups (Venn diagrams in **Figure 5B)**. These data suggest that LAIR-1+ CD8+ T cells had distinct expression kinetics when compared to their LAIR-1- counterparts during SIV infection.

**Figure 5.**
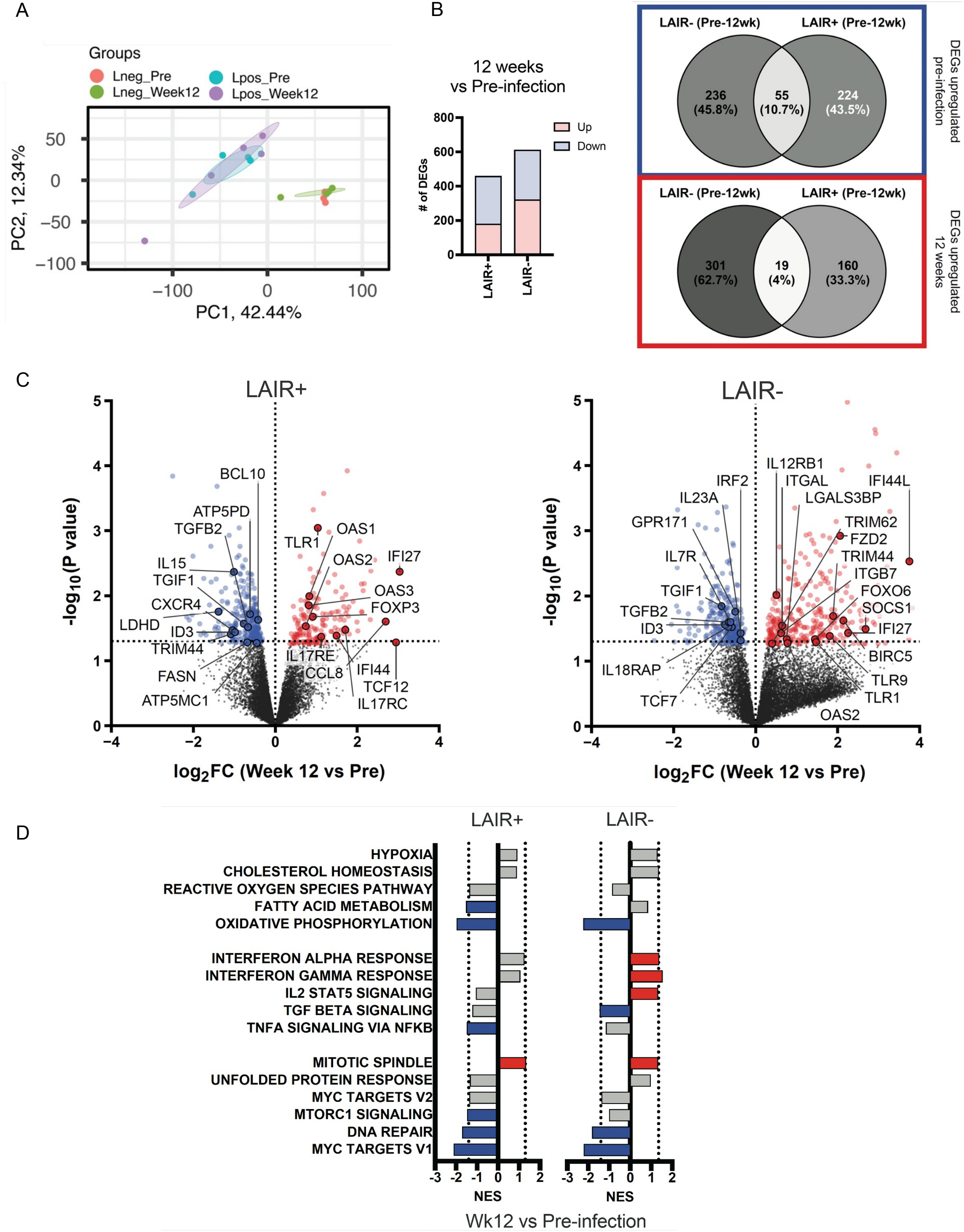
Transcriptomic profile of LAIR-1+ CD8+ T cells during chronic SIV infection displays reduced cell cycling and metabolism signaling: **(A)** Principal component analysis (PCA) of LAIR-1+ and LAIR-1- CD8+ T cell gene expression during pre-infection and chronic SIV infection. **(B)** Comparing the differentially expressed genes during pre-infection and chronic SIV infection, a Venn diagram represents overlapping differentially expressed genes between pre-infection and chronic infection. **(C)** The Volcano plot highlights the differentially expressed genes between pre-infection and chronic SIV infection states for LAIR-1+ (left) and LAIR-1- (right) CD8 T cells. **(D)** Gene set enrichment and pathway analysis comparing pre- and post-SIV infection (week 12) in LAIR-1+ and LAIR-1- cells.

Next, we generated volcano plots and highlighted key differentially expressed genes at 12 weeks post- vs pre-infection for both the LAIR-1+ and LAIR-1- CD8+ T cell subsets. Our data show that key genes associated with cell quiescence/lack of differentiation were higher pre-infection in both subsets, where the highly expressed genes included ID3 and TGIF1 **(Figure 5C, Supplemental Tables 1 and 2)**. Multiple interferon-stimulated genes (including *OAS*, *IFI44*, and *IFI27, SOCS1*, *TRIM44*) were upregulated in LAIR-1+ and LAIR-1- CD8 T cells after infection. *FOXP3* and *IL17RC* were increased in LAIR-1+ CD8 T cells after infection, while *IL12RB1* was elevated in LAIR-1- CD8 T cells **(Figure 5C, Supplemental Tables 1 and 2)**.

To get a better understanding of the mechanistic pathways that are altered in the LAIR-1+ and LAIR-1- CD8+ T cell subsets during infection, we performed Gene Set Enrichment Analyses using the gene sets in the Hallmark Module of MSigDB **(Supplemental Tables 3 and 4)**. These analyses revealed that 12-week post-infection (vs pre-infection), a downregulation of pathways associated with cell cycling (MYC targets, DNA repair) and oxidative phosphorylation was significantly reduced in both LAIR-1+ and LAIR-1- CD8+ T cells at Week 12 post-infection **(Figure 5D)**. In contrast, only the LAIR-1+ CD8+ T cells had a significant reduction in the fatty acid metabolism gene set (where leading-edge genes included *CPT1A* – an enzyme crucial for regulation of beta-oxidation and *FASN* – an enzyme known to promote fatty acid synthesis) **(Figure 5D, Supplemental Figure 3 B and C)**. More importantly, unlike the LAIR-1+ CD8+ T cells, the LAIR-1- CD8+ T cell subsets have significantly higher expression of interferon signaling response genes (leading edge genes included master regulators of interferon signaling: *STAT1, STAT4, IRF7*, *IRF8*, and effector molecules like *GZMA, FCGR1A*), IL2-STAT5 response gene sets (leading edge genes included both *IL2RA* and *IL2RB*) and reduced TGF-beta signaling (leading edge genes included *SMAD3, ID3* and *APC*) at 12 weeks post-infection vs pre-infection **(Figure 5D, Supplemental Figure 3B)**. It should be noted that, when contrasting these two CD8 T cell subsets directly at either time points, the expression of effector molecules (*GZMA, GZMB, GZMK*) were higher on LAIR-1+ CD8+ T cells compared to their LAIR-1- counterparts, confirming LAIR-1+ CD8+ T cells are like effector memory subsets **(Supplemental Figure 3B).** Although the LAIR-1+ CD8+ T cells have higher levels of effector molecules, they are less polyfunctional in cytokine production (**Figure 2)**. This could suggest that LAIR-1+ CD8+ T cells are more terminally differentiated cells compared to LAIR-1- CD8+ T cells. Further studies need to be conducted to understand what drives these differential phenotypes in these LAIR-1+ CD8+ T cells.

### LAIR-1 blockade using LAIR-1-Fc is safe and restores the function of SIV-specific CD8+ T cells during chronic SIV infection

LAIR-1 is upregulated on SIV-specific CD8+ T cells during chronic infection; however, the importance of this LAIR-1 inhibitory signaling pathway in regulating T cell function during chronic SIV infection *in vivo* is not known. Since LAIR-1+ SIV-specific CD8+ T cells show less proliferative capacity, we initially conducted *in vitro* experiments to evaluate the effect of LAIR-1 blockade on the proliferative capacity of SIV-specific CD8+ T cells. LAIR-1 blockade was achieved using LAIR-Fc specific to macaque LAIR-1, which inhibits the interaction between macaque LAIR-1 and its ligands (collagen or C1q). We conducted the *in vitro* LAIR-1 blockade experiment using PBMCs obtained from chronically SIV-infected macaques (>12 weeks post-SIV) for these analyses. Stimulation with Gag peptide plus LAIR-Fc resulted in a 5- to 20-fold enhancement in the frequency of SIV-specific CD8+ T cells when compared to Gag alone stimulation using CTV assays. The *in vitro* LAIR-1 blockade augmented the proliferative capacity of these SIV-specific CD8+ T cells **(Figure 6A)**. This enhancement was apparent in all of the animals tested and ranged from two to three-fold compared to the proliferation observed in the absence of LAIR-1 blockade (**Figure 6B**). In contrast to LAIR blockade, addition of LAIR-1 ligands C1q or collagen (Col) further inhibited the proliferation of CD8+ T cells in response to Gag peptides (**Figure 6A-B, Supplemental Figure 4A**).

**Figure 6.**
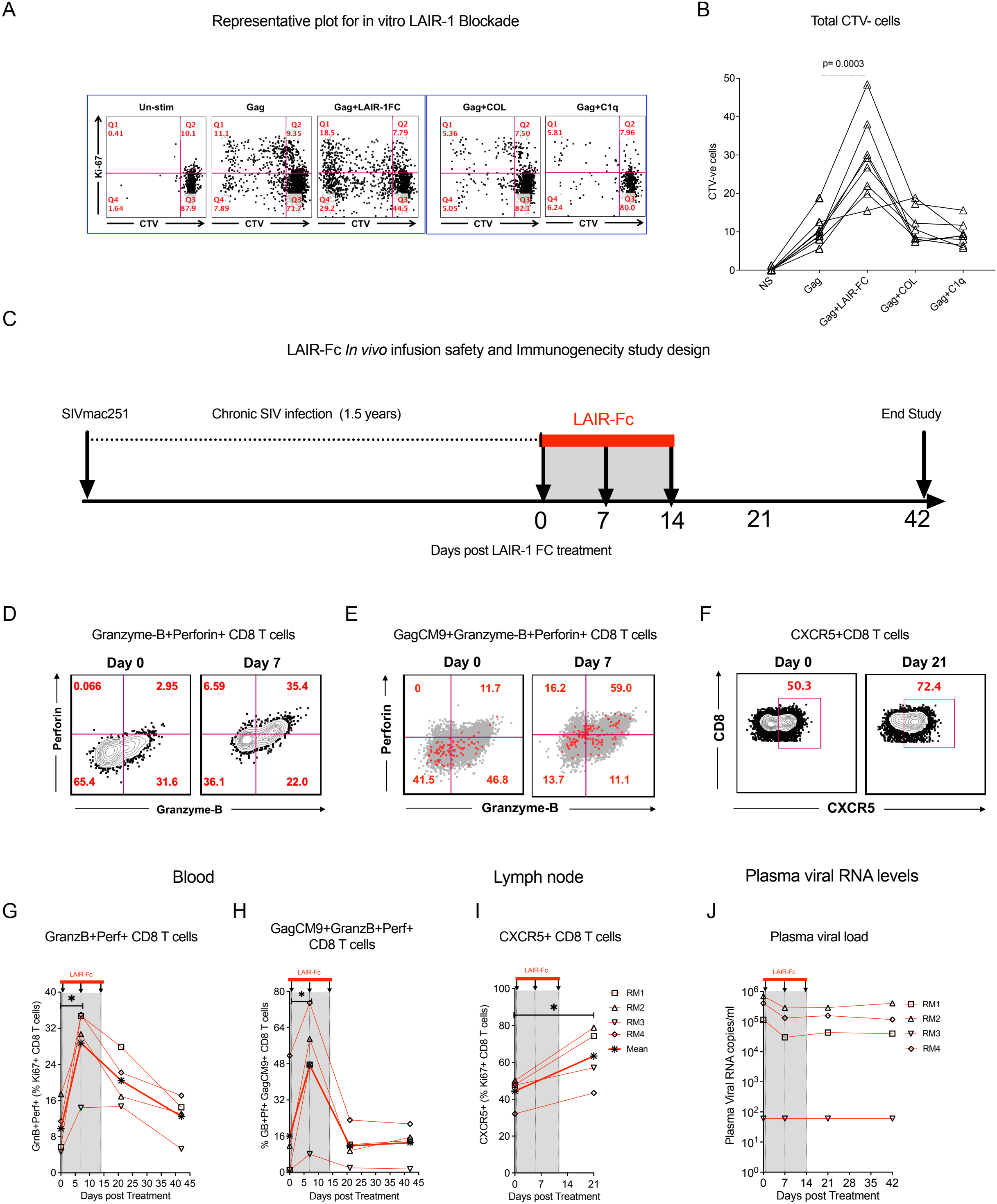
LAIR-1 blockade using LAIR-Fc restores the function of SIV-specific CD8+ T cells during chronic SIV infection: **(A)** Representative Ki67 staining and cell trace violet (CTV) dilution by CD8+ T cells from infected animals after *in vitro* culture with Gag peptide (or unstim) in the presence and absence of LAIR-Fc, collagen, and C1q. **(B)** Plots show total CTV- cells in unstimutated (NS) and after Gag stimulation alone or in the presence and absence of of LAIR-Fc, collagen and C1q. **(C)** Study design of *in vivo* LAIR-1 infusion in Rhesus macaques. Representative expression of granzyme B and perforin on **(D)** total or **(E)** GagCM9+ SIV-specific CD8+ T cells in the blood. **(F)** Representative expression of CXCR5+ on CD8+ T cells in the lymph node. Frequency of granzyme-B+ Perforin+ **(G)** on total CD8+ T cells and **(H)** GagCM9+ CD8+ T cells in the blood. **(I)** Frequency of CXCR5+ CD8+ T cells in the lymph node. **(J)** Kinetics of plasma SIV viral RNA levels pre and post LAIR-1 FC infusion.

We then conducted *in vivo* experiments using recombinant macaque LAIR-Fc in chronically SIV-infected macaques to assess the safety and immune restoration potential of the LAIR-1 blockade. Four chronically SIV-infected macaques received the LAIR-1-Fc (250µg/kg body weight) on days 0, 7, and 14 intravenously, and these animals were followed up for 42 days post-treatment **(Figure 6C).** First, we evaluated the safety of LAIR-Fc treatment, and we performed an extensive analysis of serum chemistry, lipids, liver and kidney enzymes, and complete blood count following LAIR-Fc treatment. These analyses revealed no significant alterations in any of the parameters tested with the administration of three consecutive doses of LAIR-Fc during chronic SIV infection. These findings demonstrate that *in vivo* LAIR-1-Fc treatment during chronic SIV infection is safe and does not result in any observable toxicity **(Supplemental Tables 5 and 6)**. We next investigated the effect of LAIR-1 blockade on T cells. There was no significant change in the frequency of effector, central memory, and total CD8+ T cells in blood or their proliferation and follicular homing **(Supplemental Figure 5A)**. We then analyzed the effect on SIV-specific CD8+ T cells. We assessed CD8+ T cell responses to the immunodominant epitope, GagCM9, using MHC class I tetramer in all four macaques that expressed the Mamu A*01 histocompatibility allele. SIV-specific effector and central memory CD8+ T cells, their proliferation and follicular homing markers trended higher following the initial dose of LAIR-Fc blockade, and this trend was comparable across the group in blood **(Supplemental Figure 5B)**. Notably, *in vivo* LAIR-1 blockade was associated with a significant increase in the frequency of cytotoxic SIV-specific CD8+ T cells in blood following LAIR-Fc treatment **(Figure 6D, E**). Indeed, Gag-CM9+Perforin+Granzyme-B+ CD8+ T cells expanded rapidly and peaked by day 7 in all animals tested at 2.5 to 11-fold higher levels than their respective levels on day 0 (**Figure 6G, H**). While there were no significant differences observed in the frequencies of total or Gag-CM9-specific CD8+ T cells in the lymph node after LAIR-1 blockade, there was an increase in SIV-specific Ki67+ CD8+ T cells and central memory phenotypes in 3 out of 4 animals in the LN following LAIR-1 blockade **(Supplemental Figure 5C)**. In addition, there was a significant enhancement of total CXCR5+ CD8+ T cells in the LN after LAIR-1 blockade **(Figure 6F, I)**. Interestingly, CD4+ T cells showed an upward trend following *in vivo* LAIR-1 blockade. In contrast, proliferating CD4+ T cells exhibited a decreasing trend following LAIR-1 blockade. Similarly, we observed an increased trend of effector memory CD4+ T cells, whereas central memory CD4 and CXCR5+ CD4s remained comparable in blood **(Supplemental Figure 6A)**. In lymph nodes, total CD4+ T cells, proliferating CD4 T cells, CXCR5+ CD4+ T cells, and central and effector memory CD4+ T cells were comparable before and after LAIR-1 blockade **(Supplemental Figure 6B)**.

To understand the therapeutic benefit of the LAIR-1 blockade, we assessed the kinetics of viral RNA levels in plasma until 7 weeks (42 days). There was no detectable viremia at any time point in one animal **(Figure 6J)**. The remaining 3 animals all showed a ∼10-fold drop in plasma viremia during the first week post LAIR-Fc treatment. The reduction in plasma viral RNA levels was not enhanced by further doses of LAIR-Fc but was maintained for 42 days **(Figure 6J)**. Collectively, our preliminary data indicate that, *in vivo* LAIR-1 blockade enhances the functional virus-specific CD8+ T cell responses during chronic SIV infection. However, further studies are required to explore the mechanisms induced by LAIR-1 blockade during chronic infection.

## Discussion

The current study revealed high and persistent expression of LAIR-1 on cells recognizing the Gag-CM9 epitope of the SIV Gag protein during chronic SIV infection, suggesting a potential functional role of this biomarker. Furthermore, SIV-specific effector memory CD8+ T cells expressed significantly higher levels of LAIR-1 than central memory CD8+ T cells, indicating that LAIR-1 is mainly expressed on highly functional effector memory CD8 T cells compared to other memory CD8+ T cell subsets. Although they are expressed on the effector memory CD8 T cells, they lack the capacity to proliferate and poly functional cytokine production, which is a hallmark of exhausted CD8 T cell phenotypes (30–32). It is also interesting to know that when considering other inhibitory receptors such as PD-1, CTLA-4, LAG-3, TIM-3(30); LAIR-1 is unique in its expression that, it is expressed highly on the effector memory CD8 T cells both during SIV naïve and SIV infected conditions, and more expression seen during high inflammation and during chronic SIV infection. The LAIR-1 expression on the SIV-specific CD8 T cells correlates positively with plasma viral RNA levels.

In addition to the LAIR-1 expression on the CD8 T cells, it’s functional ligands collagen(19) and C1q (21) were also elevated during SIV infection. It has been shown that during chronic SIV infection there is an accumulation of collagens in the lymph nodes (33), Similarly increased collagen deposition was demonstrated in the lymphoid tissues of people living with HIV (PLWH) (34, 35). The collagen deposition is associated with decreased CD4 T cells during SIV and HIV infection, which may also alter the CD8 T cell function, because of the loss of CD4 T cell help in the LN microenvironment(33). Like the observations, we also see the higher expression of collagen in the LN of SIV infected animals. Like the collagen, LAIR-1 also shown to bind to collagen like domains C1q and it has been shown to dampen T cell activation. Previous studies have reported that C1q expression is markedly upregulated in the central nervous system (CNS) during early SIV infection and remains elevated throughout disease progression (36). Similarly, C1q expression were significantly increased in SIV-infected monkeys compared with uninfected controls (37). In the current study, we show C1q expressing non-classical monocytes were inversely associated with lower frequencies of virus-specific effector and central memory CD8 T cells. Similarly, C1q expressing M-MDSCs and PMN-MDSCs shows inverse correlation with the SIV specific CD8 T cells and SIV-specific effector memory CD8 T cells. In contrast, the C1q positive PDCs and PMN-MDSCs were corelated with higher levels of LAIR-1+ CD8 T cells suggesting that LAIR-1 expression correlates directly with these subsets. Overall, these findings demonstrated the possibility that C1q: LAIR-1 interactions contribute to the regulation of CD8 T cell responses during SIV infection, although the underlying mechanisms and functional consequences remain to be established.

The mechanistic differences between the LAIR-1+ and LAIR-1- CD8+ T cells during chronic SIV infection from bulk RNA sequencing suggest that LAIR-1+ CD8+ T cells during chronic SIV infection display reduced TNF alpha signaling, cell cycling, and cell metabolism signaling during chronic infection versus pre-infection, these signaling pathways were consistent with previously reported hallmark features of T cell exhaustion pathways (30, 38, 39). It is on interest to note that, there was a minimal overlap between the up and downregulated genes pre and post-SIV infection, with only few genes commonly differentially expressed in both LAIR-1+ and LAIR-1- groups. Importantly, the key genes associated with cell quiescence/lack of differentiation were higher in pre-infection in both subsets, where the highly expressed genes included ID3 and TGIF1. Multiple interferon-stimulated genes (including *OAS*, *IFI44*, and *IFI27, SOCS1*, *TRIM44*) were upregulated in LAIR-1+ and LAIR-1- CD8 T cells after infection. The T cell master regulatory transcription factor (*FOXP3)* and *IL17RC* that were induced post inflammatory conditions were increased in LAIR-1+ CD8 T cells after SIV infection, while *IL12RB1* involved in promoting pro-inflammatory Th1 and Th17 cytokines was elevated in LAIR-1- CD8 T cells. Overall these analyses revealed that during chronic SIV infection, a downregulation of pathways associated with cell cycling (MYC targets, (40), DNA repair (41)) and oxidative phosphorylation(42) was significantly reduced in both LAIR-1+ and LAIR-1- CD8+ T cells. In addition to these pathways, only the LAIR-1+ CD8+ T cells had a significant reduction in the fatty acid metabolism gene set(43), which are important for enhancing CD8 T cell effector functions(43, 44). More importantly, unlike the LAIR-1+ CD8+ T cells, the LAIR-1- CD8+ T cell subsets has significantly higher expression of interferon signaling response genes, STAT5 response gene sets and reduced TGF-beta signaling (45) during chronic infection. It should be noted that, when contrasting these two CD8 T cell subsets directly at either time points, the expression of effector molecules was higher on LAIR-1+ CD8+ T cells compared to their LAIR-1- counterparts, confirming LAIR-1+ CD8+ T cells are like effector memory subsets. Although the LAIR-1+ CD8+ T cells have higher levels of effector molecules, they are less polyfunctional in cytokine production(2, 30, 46). All together these data demonstrate that LAIR-1+ CD8+ T cells had distinct gene set expression kinetics when compared to their LAIR-1- counterparts during SIV infection. More studies are warranted to elucidate these functions in tissue levels to understand what drives these differential phenotypes in these LAIR-1+ CD8+ T cell impairment.

Blockade of the LAIR-1 pathway enhanced the proliferative capacity of virus-specific CD8+ T cells both *in vitro* and *in vivo*, demonstrating that the LAIR-1 inhibitory pathway might be operational during chronic SIV infection. Our results align with recent findings from cancer studies: LAIR-1 blockade using either an LAIR-1 antibody or CAR T cells or LAIR-2-Fc protein remodels the tumor microenvironment, enhances CD8+ T cell infiltration and activation, and leads to improved tumor clearance and survival across various cancer models (23, 26, 27). These results strongly suggest that LAIR-1 blockade may play an important role in regulating CD8+ T cell dysfunction during pathogenic SIV infection in macaques. Our results in SIV-infected macaques are similar to those that have recently been reported in studies on cancer (47) and HBV (24) and HCV infection (25) are aligned with our current findings, indicating that T cell dysfunction may occurs through LAIR-1-dependent CD8+ T cells.

In conclusion, our results clearly demonstrate that *in vivo* blockade of LAIR-1 during chronic SIV infection is safe and results in rapid expansion and restoration of SIV-specific polyfunctional CD8+ T cells. Impressively, the expansion was observed with blockade performed during the chronic infection even under conditions of high levels of persisting viremia and AIDS. Expansion was also observed in LN tissues, a preferential site of SIV/HIV replication (48, 49). In summary, these results suggest that LAIR-1 is an inhibitory receptor on SIV-specific CD8+ T cells that can be targeted therapeutically with an agonist antibody or LAIR-Fc to enhance the magnitude and function of SIV-specific CD8+ T cells during chronic viral infection, which can lead to better viral control during chronic SIV/HIV infection. The therapeutic benefits of LAIR-1 blockade can be improved further by using an antibody that blocks LAIR-1 interactions with it’s ligands, and combination therapy with antiretrovirals, checkpoint inhibitors such as anti-PD-1, anti-CTLA-4 and/or therapeutic vaccination.

## Methods

### Sex as a biological variable

Given the limited number of animals, all data were obtained from male Rhesus Macaques (RM); therefore, sex as a biological variable was not considered in our *in vitro* and *in vivo* NHP experiments **(Supplemental Table 8)**.

### Study design

This study aimed to investigate the role of LAIR-1 expression on SIV-specific CD8 T cells during chronic SIV infection and to test the *in vitro* and *in vivo* blockade of LAIR-1 for therapeutic strategies to restore CD8 T cell function during chronic SIV infection. To test this hypothesis, 22 adult Indian rhesus macaques were obtained from the ENBRC breeding colony. All macaques used in this study were intrarectally infected with 1000 TCID50 of SIVmac251. They were confirmed negative for Mamu B08 and Mamu B17 alleles, as well as free of simian retrovirus type D or simian T-lymphotropic virus type 1. SIV-uninfected samples were collected before SIV infection served as SIV-naive samples. The kinetics of LAIR-1 expression during acute and chronic SIV infection were studied using samples from 15 Indian rhesus macaques. Additionally, 4 chronically SIV-infected rhesus macaques were used in the study for the *in vivo* LAIR-1 blockade experiment.

### Sample collection and processing

EDTA-anticoagulated blood samples were collected regularly and used for a complete blood count, routine chemical analysis, and immunostaining. Plasma was separated by centrifugation within 1 hour of phlebotomy. Peripheral blood mononuclear cells (PBMC) were separated from whole blood collected in CPT tubes containing sodium citrate (BD Biosciences) as previously described (50). Axillary lymph node tissues were collected from humanely euthanized macaques at the necropsy time points for microscopic analysis. While LN samples were collected on day 0 and 21 after LAIR-1 *in vivo* infusion for immunophenotyping as previously described (51).

### Immunophenotyping by flow cytometry

Whole blood was stained with LIVE/DEAD Near-IR Dead Cell, stained on the surface using antibodies specific to respective cell markers, incubated at room temperature for 30 minutes, and then treated with 1× BD Biosciences FACS lysing solution for 10 minutes at room temperature, permeabilized with 1× BD Biosciences permeabilizing solution for 10 minutes at room temperature, washed with FACS wash, stained intracellularly using antibodies specific to the respective intracellular markers, washed 2× with FACS wash, and assessed by flow cytometry, as described previously (51, 52).

### Antibodies for flow cytometry analysis

All antibodies, unless specified otherwise, were purchased from BD Biosciences, and clone information is given in parentheses. In this study, cells were stained with fluorochrome-conjugated antibodies specific for the following antigens: CD3 (clone SP34-2), CD8 (clone SK1), CD4 (clone L200), CD95 (Clone DX2), CD28 (Clone 28.2), LAIR-1 (clone DX26), Ki67 (clone B56), perforin (clone Mab-Pf344), granzyme B (GB11), CXCR5 (MU5UBEE), Gag-CM9 (CTPYDINQM)-*Mamu-A*01* tetramer (NIH tetramer core), and LIVE/DEAD fixable Near-IR Dead Cell stain (Invitrogen), each conjugated to different fluorochromes. Following staining, cells were acquired using LSRII and BD Symphony (BD Biosciences, San Jose, California).

### Intracellular cytokine staining

Mononuclear cells were stimulated with Gag peptide (0.1 μg/ml) (NIH AIDS Reagent Program) in RPMI 1640 containing 10% FBS (R10). For all samples, anti-CD107a (FITC, clone H4A3) was included at a concentration of 20 µL/mL, and Golgi Plug (brefeldin A) and Golgi Stop (monensin) were added at 6 µg/mL. These samples were incubated for 6 hours at 37°C in 5% CO_2_. After stimulation, cells were washed with FACS wash buffer and stained for surface markers, including CD3-BUV395 (clone SP34-2), CD8-BUV496 (clone SK1), CD4-BV650 (clone OKT4), and LIVE/DEAD Near-IR Dead Cell stain (Life Technologies) at room temperature for 30 minutes. The cells were washed once with FACS buffer and then fixed with Cytofix/Cytoperm (BD Pharmingen BD554722) for 20 minutes at 4°C and washed with Perm wash (BD Pharmingen BD554723) and stained intracellularly), TNF-α-PE Texas Red (clone MAb11), INF-γ-Alexa Fluor 700 (clone B27), CD107a-FITC (clone H4A3) and IL-2-BV605 (clone MQ1-17H12). At the end of stimulation, cells were washed once with FACS wash (PBS containing 2% [vol/vol] FBS and 0.25% of sodium azide) and resuspended in PBS containing 1% formalin. Cells were acquired on a BD Symphony, and Biosciences LSRFortessa with 5 to 4 lasers respectively and analyzed using FlowJo software (Tree Star Inc.). At least 55,000 events were acquired for each sample as described previously (46, 51).

### In Vitro blockade of LAIR-1

Approximately 1×10^6^ PBMCs were stimulated in a polypropylene tube with a total volume of 200µl in RPMI containing 10% FBS at 37 °C under 5% CO_2_ overnight. Cells were stimulated with Gag peptide (SIV Gag, Cat# 6204) at a final concentration of 0.1 μg/ml. Unstimulated cells in the presence and absence of blocking antibodies served as negative controls. For LAIR-1-Fc blockade, duplicate cultures were set up, and macaque-derived LAIR-1-Fc (courtesy of the Resource for Nonhuman Primate Immune Reagents) was added to a final concentration of 10 μg/ml 30 min before the addition of stimulus. After overnight incubation, cells were stained on the surface for CD3-BUV395 (clone SP34-2), CD8-BUV496 (clone SK1), LAIR-1-PE (clone DX26), Ki67-PE-Cy7 (clone B56), and LIVE/DEAD Near-IR Dead Cell stain (Life Technologies). For these experiments, cells were acquired on LSRII and analyzed using FlowJo software (Ashland, Oregon, USA).

### CTV Proliferation Assay

For proliferation assays, PBMC were pre-stained with CellTrace™ Violet Cell (#C34571, Thermo Fisher Scientific) as described before (53), and approximately 1×10^6^ PBMC were stimulated in 24-well plates with a volume of one ml in RPMI containing 10% FBS at 37 °C under 5% CO_2_ for six days. Cells were stimulated with Gag peptide (specific for SIV Gag, Cat# 6204, obtained from NIH AIDS Research and Reference Reagent Program) at a final concentration of 1.0 μg/ml. Unstimulated cells in the presence and absence of blocking antibodies served as negative controls. The LAIR-1 ligands, type 1 collagen and complement component C1q, were added to the culture at the concentration of 10 μg/ml. In instances where LAIR-Fc blocking solution was used, duplicate cultures were set up, and LAIR-Fc was added to a final concentration of 10 μg/ml 30 min before the addition of stimulus. At the end of six days, cells were stained for CD3 (clone SP34-2), CD4 (clone OKT40), CD8 (clone SK1), LAIR-1 (clone DX26), CD95 (clone DX2), Ki-67 (B56), and CD28 (clone CD28.2). For these experiments, cells were acquired on LSRII and analyzed using FlowJo software (Ashland, Oregon, USA). Details of reagents used were displayed in **Supplemental Table 7**.

### FACS cell sorting

Mononuclear cells isolated from PBMCs were stained for CD3-BV605 (clone SP34-2), CD4-BUV395 (clone L400), CD8-BUV496 (clone SK1), and LAIR-1-PE (clone DX26) Sorting of LAIR-1+ and LAIR-1– CD8 T cells was performed using a FACS Aria (BD Biosciences). Post-sorting FACS analysis determined that sorted CD8+ T cell subsets were, on average, more than 98% pure.

### RNA-Seq and downstream analyses

RNA was extracted from sorted LAIR-1+ and LAIR-1– CD8 T cells from blood, which were stored at −80°C in RLT buffer with 1% 2-ME using RNeasy Mini kits (QIAGEN) with DNase digest and QIAcube automation stations. Extracted RNA was quantified using a NanoDrop 2000 spectrophotometer (Thermo Fisher Scientific), and the quality was assessed by Bioanalyzer analysis (Agilent Technologies). Ten nanograms of total RNA were used as input for cDNA amplification using 5′ template-switch PCR with the Clontech SMART-Seq v4 Ultra Low Input RNA kit. Amplified cDNA was fragmented and appended with dual-indexed barcodes using Illumina Nextera XT DNA Library Prep kits. The amplified libraries from both sets were validated by capillary electrophoresis on the Agilent 4200 TapeStation. The libraries were normalized, pooled, and sequenced on the Illumina HiSeq 3000 system employing a single-end 101-cycle run at average read depths of 30 × 106 reads per sample. Reads were mapped to the MacaM version 7 assembly of the Indian rhesus macaque genomic reference (54) with Rhesus Genome using STAR (version 2.5.2b) with default alignment parameters (55) (https://www.unmc.edu/rhesusgenechip/index.html). Abundance estimation of raw read counts per transcript was done internally with STAR using the HTSeq-count algorithm (56). As defined previously (57), these transcript counts were normalized by TMM (trimmed mean of M values) by correcting for library sizes. Where required, differential expression per gene (versus the outcome of interest, i.e., LAIR-1 MFI or LAIR-1+/– groups) was computed using generalized linear modeling (edgeR package in R). To assess the enrichment of pathways, gene sets were obtained from the c2 module of the Molecular Signatures Database (MSigDB) (v7.4). Next, fGSEA (from the fGSEA package in R) on a pre-ranked table of genes (sorted by log-fold change) was used to compute the enrichment of each pathway and define leading-edge genes that drove the enrichment. Finally, sample-level enrichment analyses were done to concatenate leading-edge genes into a per-sample score, and these scores were presented as heat maps. Unless specified otherwise, all transcriptome analyses were conducted in R, and P values less than 0.05 were considered significant.

### Principal Component Analysis (PCA), differentially expressed gene (DEG), and pathway analyses

Principal Component Analysis (PCA) was performed on the whole-transcriptome data collected from sorted LAIR-1+ and LAIR-1- CD8 T cells pre- and 12 weeks post-SIV infection. One sample was identified as an outlier using robust regression and outlier detection – this sample was eliminated for visualization in the main figure, but PCA with the outlier is shown in **Supplemental Figure 3C**. The PCA was generated using the scaled and centered prcomp function in R. To compare differential gene expression across different treatment groups, a generalized linear model (GLM) was fitted to the transcriptomic data, utilizing the edgeR package in R **(see Supplementary Tables 1 and 2)**. Gene Set Enrichment Analysis (GSEA) was carried out using the Hallmark module from MSigDB. Briefly, all detectable genes in the whole transcriptome were pre-ranked in decreasing order of the “(negative)log_10_P.value*log_2_FC” (used for group comparison between LAIR-1+ and LAIR-1- groups). GSEA was run as described previously and normalized enrichment scores and P values were calculated **(see Supplementary Tables 3 and 4)**. Multiple testing was done using the Benjamini-Hochberg (BH) procedure for both DEG and GSEA analyses, and corrected p-values are shown in supplementary tables. These leading-edge genes for key pathways are shown in row-normalized heatmaps. For heatmap generation, the heatmap package in R version 4.0.3 was utilized, with clustering of rows based on the Ward.D2 method and Euclidean distance, or GraphPad Prism 9 was used.

### Immunohistochemistry

Paraffin-embedded tissue sections (5µm thickness) were mounted on glass positively charged slides, which were used for all staining procedures. The tissue sections were deparaffinized in xylenes followed by graded ethanol and then hydrated in double-distilled water. Antigen retrieval was performed by heating sections in 1 X DIVA Decloaker reagent (Biocare Medical) in a pressure cooker (Biocare Medical) followed by cooling to room temperature. All slides were stained using the IntelliPath FLX autostaining system (Biocare Medical) under experimentally determined optimal conditions. This included blocking tissues with Blocking Reagent (Biocare Medical) for 10 minutes, followed by an additional blocking step with TNB (0.1 M Tris-HCL (pH 7.5), 0.15 M NaCl, and 0.5% Blocking Reagent (NEN)) containing 2% Blocking Reagent and 100 µg/mL goat ChromePure IgG (Jackson Immunoresearch) for 10 minutes at room temperature. Endogenous peroxidase was blocked with 1.5% (v/v) H_2_O_2_ in TBS (pH 7.4). Primary antibodies were diluted in TNB containing 2% Blocking Reagent and 100 µg/mL goat ChromePure IgG for 1 h at room temperature. Anti-collagen-1 (Sigma; C2456), and LAIR-1 (LS Bio; LS-B8316) were added and incubated overnight at 4°C. Secondary HRP antibodies (GBI) were added after washing three times in TBST. DAB (Vector Laboratories) was added per instructions and counterstained with hematoxylin and mounted in Permount (Fisher Scientific) as described previously (58).

### Confocal Microscopy

Tissue imaging of paraffin-fixed tissue sections was performed as described previously (47). Briefly, 4% paraformaldehyde (PFA) fixed paraffin sections of LN tissues were cut to a thickness of 5–8 µm using a microtome. Tissue sections were deparaffinized, and antigen retrieval was performed using citrate buffer (pH 6.0). Sections were blocked with PBS carrying 2% BSA, 2% donkey serum, and 0.025% Triton X-100 for 1 hour at room temperature. After 3 washes with chilled PBS, tissue sections were subjected to overnight incubation with primary antibodies in 1% BSA and 0.025% Triton X-100–supplemented PBS. The primary antibodies contained rat anti-human CD3 (Bio-Rad, MCA1477), CD8 (SK1), collagen-1 (#C2456, Sigma), and goat anti-LAIR-1 (BD, DX26). The next day, primary antibodies were washed off using chilled PBS followed by incubation with the secondary antibodies for 1 hour at room temperature. Primary antibodies were visualized with species and isotype-specific secondary antibodies cocktail, containing anti-rat IgG–Alexa Fluor 647, anti-mouse IgG–Alexa Fluor 555, anti-goat IgG–Alexa Fluor 405, and anti-rabbit–Alexa Fluor 488. Slides were washed thrice with chilled PBS and mounted using antifade mounting media, followed by confocal imaging. Imaging was performed on Olympus FV1000 using a 20× objective, and images were analyzed using ImageJ (NIH).

### In vivo LAIR-Fc treatment

Macaques were infused with macaque-derived LAIR-1-Fc (rMamu LAIR-1-Fc) in 2 ml of saline. LAIR-Fc was administered intravenously at 250 μg/kg of body weight on days 0, 7, and 14 in four chronically SIV-infected rhesus macaques and monitored for the induction of an immune response and viral control. The LAIR-Fc is a fusion protein derived from LAIR-1, fused with macaque Fc (LALA) on its C-terminal. The gene was expressed under the CMV promoter in 293T cells. Culture supernatants were harvested, and LAIR-Fc was purified by running through Protein A resin. The protein was eluted with Acetate buffer pH 3.0 and neutralized by mixing v/v 10 (protein):1 with 1M Tris pH 10. Finally, the buffer was exchanged with 1X PBS. The LALA mutation prevents binding to FcRy or complement binding.

### Quantitation of SIV copy numbers

The SIV copy number was determined using quantitative real-time PCR as previously described (59, 60). All specimens were extracted and amplified in duplicate, with the mean result reported.

### Statistical analyses

A paired *t-test* was used for comparisons between two subsets from the same animal, while an unpaired *t*-test was used for comparisons between LAIR-Fc treated and control animals. The Spearman rank test was used for all correlations. The GraphPad Prism statistical analysis program (GraphPad Software 10.0) was used to determine *p*-values, *with* p-values less than 0.05 considered significant.

### Study approval

All animal experiments were conducted at the Emory National Primate Research Center (ENPRC), which is accredited by the American Association of Accreditation of Laboratory Animal Care International, following guidelines established by the Animal Welfare Act and the NIH for housing and care of laboratory animals. Prior approval was obtained from the Institutional Animal Care and Use Committee (IACUC) of Emory University to conduct all the experiments.

## Data availability

Data for all data points in graphs are reported in the Supporting Data Values file. Data are available from the corresponding author upon request. The bulk RNA sequencing data of LAIR-1 sequence were submitted the Gene Expression Omnibus (GEO), is an online public repository for functional genomics data (GSE253507).

## Author Contributions

VV and RRA contributed to the concept and design of the experiments. VV and RRA supervised the project. SG, SW and VV wrote the manuscript draft. VV, and SG performed experiments and analysis. AAS, RS, SEB, and GT performed RNAseq analysis. VV, SG, CI, HB and RS performed T-cell phenotyping and processed blood and tissues. SAA and FV developed and provided the LAIR-Fc for *in vitro* and *in vivo* experiments. KB, DM, and JE performed the IHC and immunofluorescence experiments. All authors reviewed and edited the manuscript and discussed the work.

## Acknowledgments

We are indebted to Dr. Rafi Ahmed for his support and suggestions throughout the study. We thank the veterinary staff at the ENBRC Animal Care facility, the CFAR virology core for assistance with viral RNA quantification, the ENBRC genomics core for sequencing support, and CFAR immunology core for help with flow cytometry. We also acknowledge the NIH AIDS Research and Reference Reagent Program for the provision of peptides. This work was supported in part by NIH grants R01AI148377, R01AI187162, R01AI176519, (to VV), CFAR ERASE AIDS-R03, Emory University CFAR grant P30 AI050409, and U19 AI109633 (to RRA, macaque core to VV), R24OD010947 (to FV) and the Office of Research Infrastructure Programs (ORIP)/NIH base grant P51 OD011132, U42 PDP11023 to ENBRC.

## Conflict of interest

The authors have declared that no conflict of interest exists.

## Supplemental Figure Legends

**Supplemental Figure 1.**
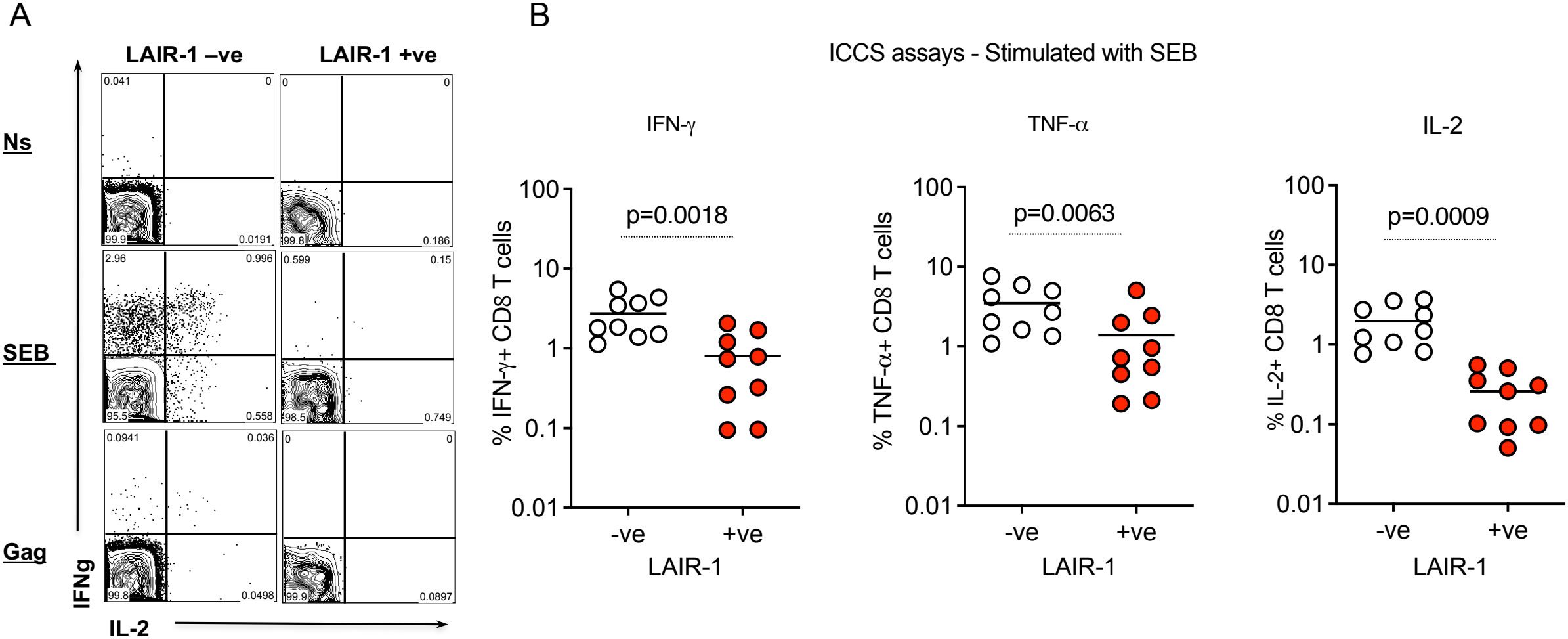
LAIR-1+ SEB specific CD8 T cells exhibit reduced cytokine production during chronic SIV infection: **(A)** Representative SEB stimulation **(B)** mean expression of TNF-α, IFN-γ, or IL-2 co-expression by SEB-responsive LAIR-1+ and LAIR-1- CD8+ T cells derived from the blood of animals at week 12 post SIV infection.

**Supplemental Figure 2.**
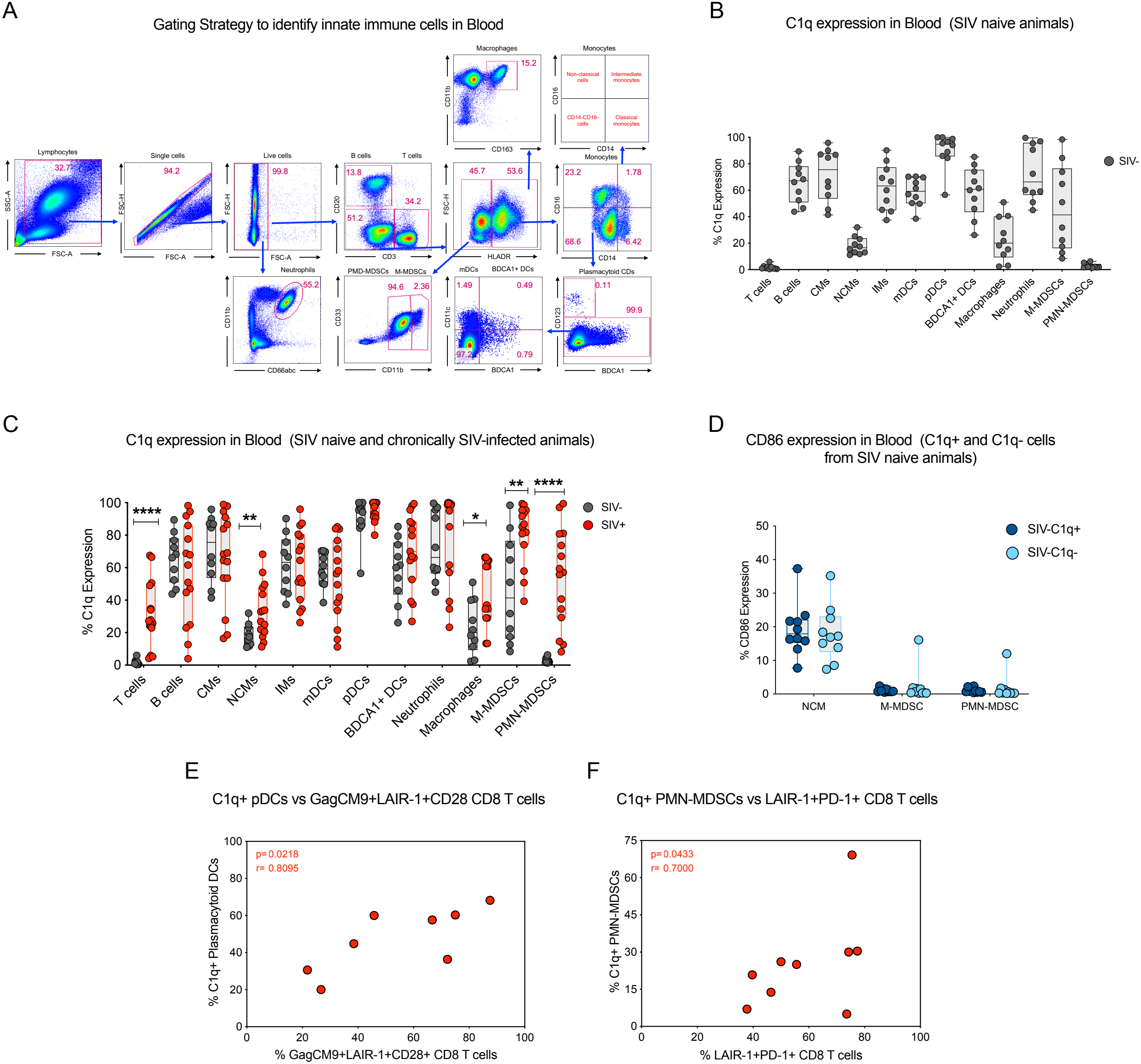
C1q expression on various immune cells pre and post SIV infection: **(A)** Representative gating strategy to identify C1q+ innate immune cells in blood. **(B).** C1q expression in various imuune cells in SIV naïve animals. **(C).** C1q expression comparing SIV naïve and SIV infected animals in blood. **(D).** CD86 expresson in C1q+ and C1q- innate cells in SIV naïve animals. (E). C1q expression in PDCs directly correlates with Gag-CM9+LAIR-1+ CD8 T cells. **(F).** C1q expression in PMN-MDSCs directly correlates with LAIR-1+PD-1+ total CD8 T cells.

**Supplemental Figure 3.**
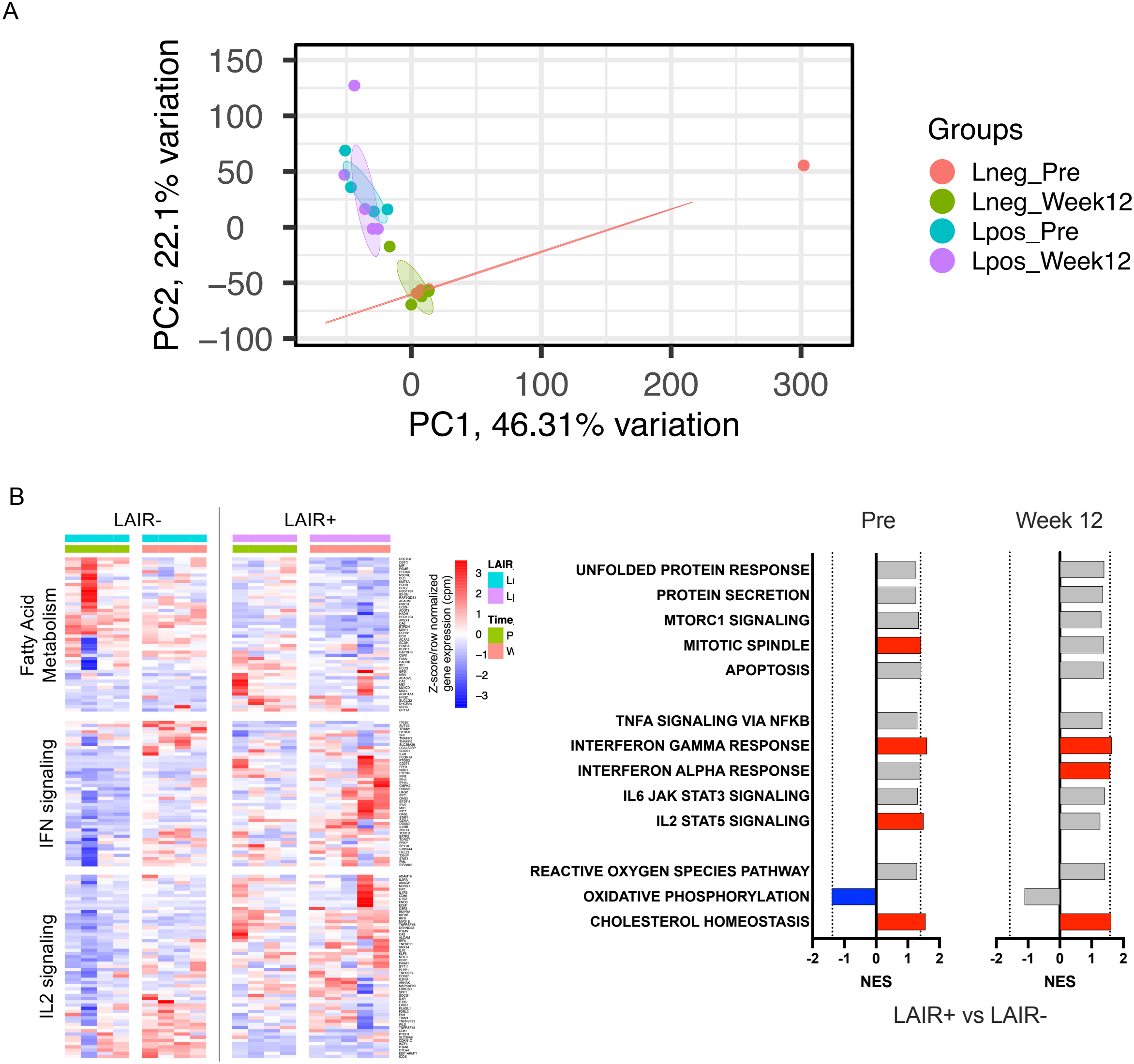
Transcription profile of LAIR-1+ and LAIR-1- CD8 Tcells pre and post SIV infection in the blood: **(A).** Primary principle componant analysis of LAIR-1+ and LAIR-1- CD8 T cells. Both pre-infection and post infection data were shown. **(B).** Fatty acid metabolism, IFN signaling, IL-2 signaling genes were displayed pre and post SIV infection on LAIR-1+ and LAIR-1- CD8 T cells. **(C).** Signaling pathways that were upregulated and downregulated were shown between LAIR-1+ and LAIR-1- CD8 T cells comparing pre- and post-SIV infection.

**Supplemental Figure 4.**
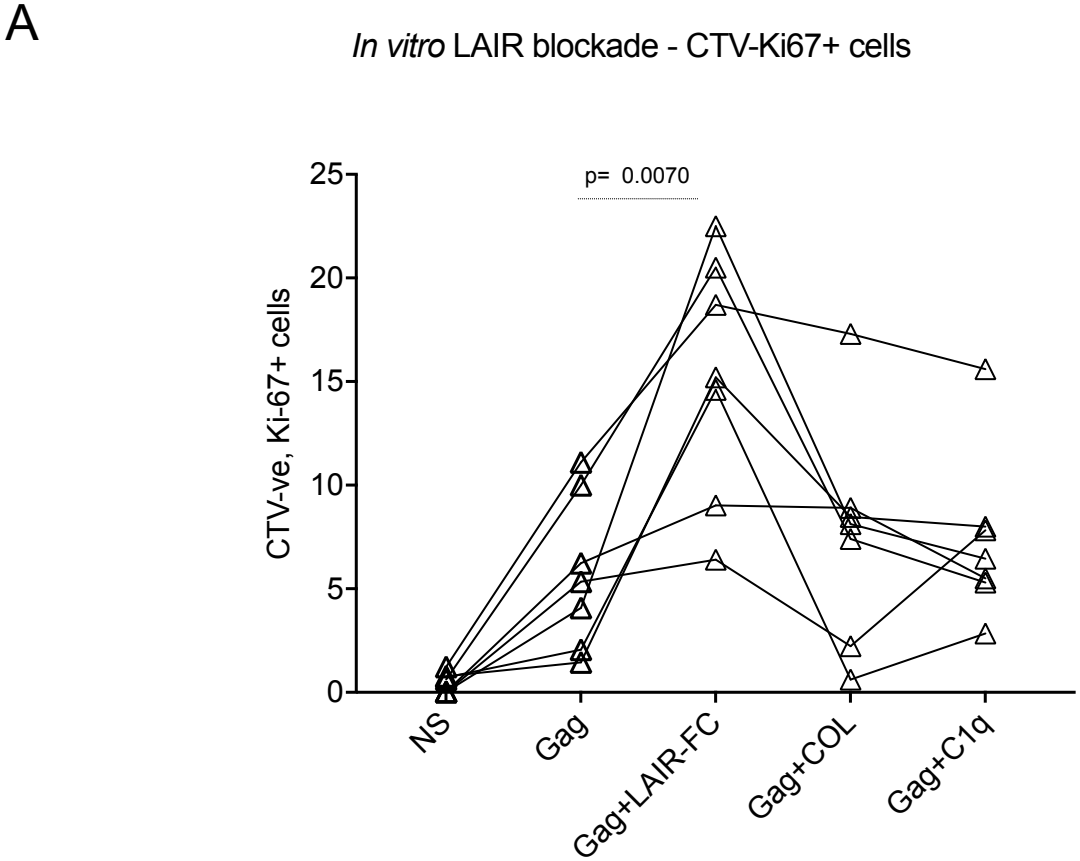
I*n vitro* LAIR-1 blockade using rmamu LAIR-1 Fc restores the proliferative capacity of SIV-specific CD8+ T cells. **(A).** Plots showing the total CTV-Ki-67+ SIV-spcefic CD8 T cells in unstimutated (NS) and after Gag stimulation alone or in the presence/absence of LAIR-1 Fc, collagen and C1q.

**Supplemental Figure 5.**
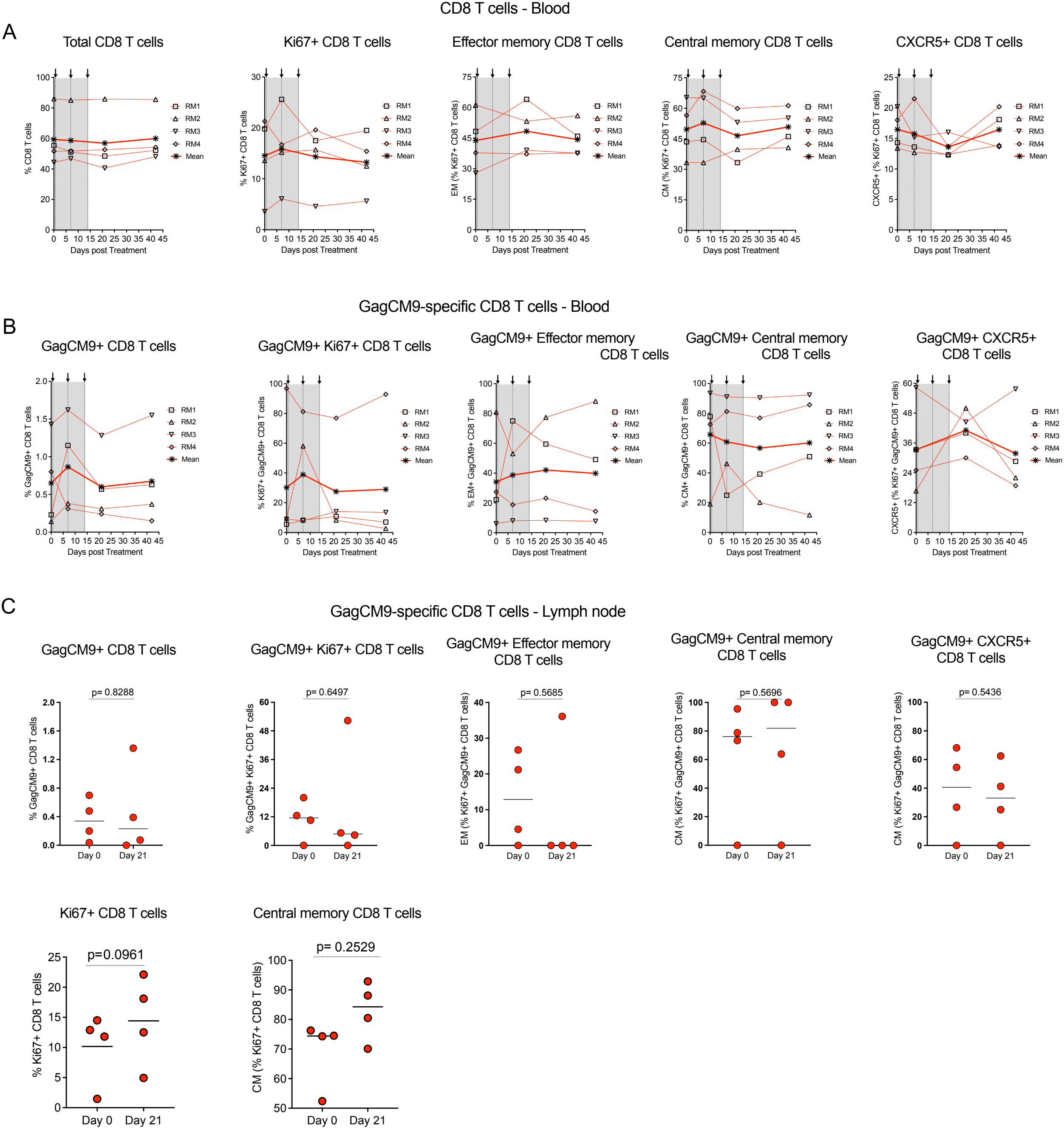
Total and SIV specific CD8 T cells pre and post *in vivo* LAIR-1 Fc administration during chronic SIV infection: **(A).** Kinetics of total CD8, ki-67+ effctor memory, central memory and CXCR5+ CD8 Tcells pre and post LAIR-1 Fc administration during chronic SIV infection.**(B).** Kinetics of Gag-CM9+, ki-67+ GagCM9+effctor memory, GagCM9+central memory and GagCM9+CXCR5+ CD8 Tcells pre and post LAIR-1 Fc administration during chronic SIV infection. **(C).** Data showing lymph node total and Gag-CM9+ CD8 T cells pre and post LAIR-Fc administration during chronic SIV infection.

**Supplemental Figure 6.**
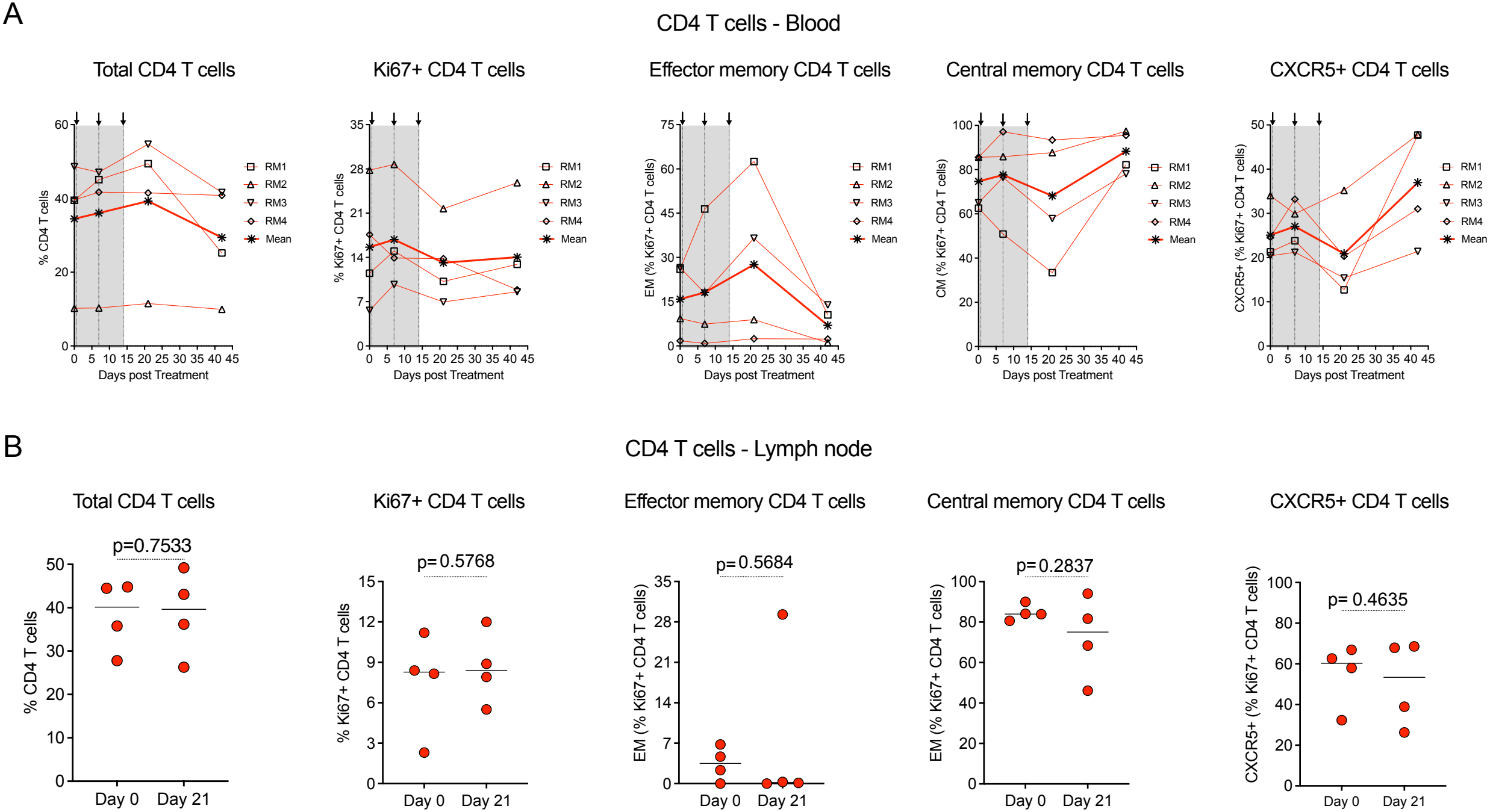
Total CD4 T cells pre and post *in vivo* LAIR-1 Fc administration during chronic SIV infection: **(A)** Kinetics of total CD4, ki-67+ effctor memory, central memory and CXCR5+ CD4 Tcells pre and post LAIR-1 Fc administration during chronic SIV infection. **(B)** Data showing lymph node total CD4 T cells pre and post LAIR-1 Fc administration during chronic SIV infection.

## Notes

### Competing Interest Statement

The authors have declared no competing interest.

