## Supplemental Table 5-8 for "LAIR-1 is a negative regulator of virus-specific CD8 T cells during chronic SIV infection"

### Supplementary Table 5: Biochemical parameters of blood pre and post LAIR-Fc treatment

| Markers | Pre LAIR-Fc infusion | Post LAIR-Fc infusion | Reference Range |
|---|---|---|---|
| **Biochemical profile** | **Day 0** | **Day 42** | |
| ALT (U/L) | 26.0 ± 8.6 | 22.5 ± 13.4 | 10-100 |
| AST (U/L) | 38.75 ± 12.41 | 23.5 ± 10.08 | 10-100 |
| Alkaline Phosphatase (U/L) | 190.0 ± 97.08 | 131 ± 26.77 | 100-250 |
| Total Bilirubin (g/L) | 0.12 ± 0.05 | 0.1 ± 0.09 | 0.0-1.0 |
| Creatinine (mg/dL) | 0.92 ± 0.22 | 0.8 ± 0.5 | 0.1-2.0 |
| Total protein (g/dL) | 7.55 ± 0.54 | 7.4 ± 1.59 | 5.0-7.0 |
| Albumin g/L | 4.02 ± 0.48 | 3.8 ± 0.2 | 2.4-3.3 |
| Globulin (g/dL) | 3.52 ± 0.9 | 2.8 ± 0.57 | 2.0-4.0 |
| Albumin/Globulin (ratio) | 1.25 ± 0.42 | 0.9 ± 0.26 | 0.5-1.0 |
| Glucose (mg/dL) | 43.5 ± 11.79 | 70.3 ± 4.03 | 70-120 |
| Cholesterol (mg/dL) | 121.25 ± 21.4 | 124.5 ± 28.29 | 100-200 |
| Triglycerides (mg/dL) | 69.25 ± 19.95 | 45.5 ± 13.07 | 28-109 |
| Blood Urea Nitrogen (mg/dL) | 16.75 ± 1.7 | 15 ± 5.09 | 10-22 |
| Blood urea nitrogen-creatinine (ratio) | 18.75 ± 3.68 | 16.5 ± 4.65 | 12.5-33.3 |
| Amylase (U/L) | 172.75 ± 24.58 | 148.3 ± 49.45 | 1000-2500 |
| Creatinine kinase (U/L) | 1693 ± 1041.5 | 377.5 ± 277.12 | 100-400 |
| Glutamic oxaloacetic transaminase (U/L) | 44.5 ± 8.66 | 37.5 ± 18.21 | - |
| Calcium (mg/dl) | 9.5 ± 0.35 | 8.8 ± 1.15 | 7.2-11.5 |
| Chloride (mEq/L) | 104.5 ± 1 | 106.3 ± 2.98 | 109-115 |
| Potassium (mEq/L) | 3.75 ± 0.2 | 3.4 ± 0.12 | 3-5.5 |
| Sodium (mEq/L) | 145.75 ± 0.95 | 143.5 ± 3.69 | 138-150 |
| Phosphorus (mg/dL) | 4.85 ± 1.0 | 4.2 ± 1 | 3-5.5 |

**Supplementary Table 6: Complete blood count pre and post LAIR-Fc treatment**

| Cell type | Pre LAIR-Fc infusion | Post LAIR-Fc infusion | | Reference Range |
| --- | --- | --- | --- | --- |
| | **Day 0** | **Day 21** | **Day 42** | |
| Red blood cells (Millions/$mm^3$) | 5.26 ± 0.53 | 5.52 ± 0.2 | 5.82 ± 0.3 | 5.50-8.50 |
| Hematocrit (%) | 41.31 ± 1.4 | 41.38 ± 1.78 | 42.7 ± 1.12 | 38-50 |
| White blood cells (per μL) | 9650 ± 2454.0 | 9010 ± 2215 | 8780 ± 2007.37 | 8000-16000 |
| Neutrophils (counts/μL) | 3274 ± 2124 | 2573 ± 865 | 2028 ± 1585 | 4800-12000 |
| Lymphocytes (counts/μL) | 4700 ± 1791 | 4235 ± 1880 | 5041 ± 1705 | 1600-4800 |
| Monocytes (counts/μL) | 635 ± 374 | 336 ± 123 | 350 ± 206 | 0-480 |
| Eosinophils (counts/μL) | 591 ± 580 | 277 ± 275 | 342 ± 175 | 80-800 |
| Basophils (counts/μL) | 29 ± 65 | 78 ± 78 | 37 ± 53 | - |
| Platelets (counts/μL) | 175750 ± 103757.3 | 160500 ± 108500 | 295250 ± 78224 | - |

### Supplementary Table 7: Reagents and Resources

#### Key resources table

| REAGENT or RESOURCE | SOURCE | IDENTIFIER |
| --- | --- | --- |
| Antibodies | | |
| Anti-CD3 | BD Biosciences | Clone SP34-2 |
| Anti-CD4 | BioLegend | Clone OKT4 |
| Anti-CD8 | BD Biosciences | Clone SK1 |
| Anti-LAIR-1 | BD Biosciences | Clone DX26 |
| Anti-Ki-67 | BD Biosciences | Clone B56 |
| Anti-CD95 | BD Biosciences | Clone DX2 |
| Anti-CD28 | BD Biosciences | Clone CD28.2 |
| Anit-CXCR5 | Invitrogen | Clone MU5UBEE |
| Anti-Perforin | MABTECH | Clone Pf-344 |
| Anti-Granzyme B | BD Biosciences | Clone GB11 |
| Anti-TNF$\alpha$ | BD Biosciences | Clone MAb11 (RUO) |
| Anti-INF$\gamma$g | BD Biosciences | Clone B27 (RUO) |
| Anti-IL-2 | BD Biosciences | clone MQ1-17H12 |
| Live/Dead | Invitrogen | L3224 |
| Anti-Collagen-1 | Sigma | C2456 |
| Anti-LAIR-1 | LSBio | LS-B8316 |
| **Viral strain** | | |
| SIVmac251 | Dan Barouch’s Lab | N/A |
| **Biological samples** | | |
| Blood | | N/A |
| PBMCs | | N/A |
| Lymph nodes | | N/A |
| **Chemicals, peptides, and recombinant proteins** | | |
| Gag-CM9 Tetramer | NIH Tetramer core facility | (CTPYDINQM)-Mamu-A*01 tetramer |

| | | |
|---|---|---|
| P11c (Peptide) | NIH AIDS Research and Reference Reagent Program | gag sequence (CTPYDINQM) |
| Gag Pool (Peptide) | NIH AIDS Research and Reference Reagent Program | ARP-6204 |
| LAIR-Fc | From Francois Villinger lab | N/A |
| Human Collagen Type I | Sigma-Aldrich | CC050 |
| Complement Component C1q | Sigma-Aldrich | C1740 |
| CellTrace™ Violet Cell Proliferation Kit | Thermo Fisher Scientific | C34571 |
| BD GolgiPlug™ | BD Biosciences | 555029 |
| BD GolgiStop™ | BD Biosciences | 554724 |
| RPMI 1640 | VWR | 45000-39 |
| Fetal Bovine Serum | GeminiBio | 100-106 |
| Penicillin-Streptomycin | VWR | 10220-718 |
| Gentamicin | Lonza | 17-518Z |
| ACK lysis | VWR | 10128-802 |
| Phosphate-Buffer Saline | Fisher Scientific | MT-46013CM |
| 1M HEPS Buffer | Lonza | 17-737E |
| Sodium Azide | Sigma | S2002 |
| BD Perm/Wash Buffer, | BD Bioscicences | BDB55472 |
| BD Cytofix/Cytoperm solution | BD Bioscicences | 554722 |
| BD FACS Lysing Solution 10X | BD Bioscicences | 349202 |
| BD FACS Permeabilizing solution 2 | BD Bioscicences | 340973 |
| Dimethyl Sulfoxide | Sigma | D2650 |
| Compensation Beads | BD Bioscicences | 552843 |
| TritonX-100 | Sigma | T8787 |
| Bovine Serum Albumin (BSA) | Sigma | A9418 |
| Donkey Serum | Sigma | D9663 |
| Phosphate Buffer Saline (PBS) | Thermo Fisher Scientific | 10010023 |
| **Critical commercial assays** | | |
| Plasma Viral RNA assay | Emory Virology Core | N/A |
| RNA Sequencing | ENPRC Genomics core | N/A |
| **Repository accession number** | | |
| NCBI | Gene Expression Omnibus | GSE253507 |

| | | |
|---|---|---|
| **Experimental models: Organisms/strains** | | |
| Indian Rehsus Macaques | ENPRC primate breeding colony | N/A |
| **Software and Algorithms** | | |
| GraphPad Prism | GraphPad | Version 10.0 |
| FlowJo | BD Biosciences | 10.9.0 |
| RStudio | posit | 2022.12.0+353 |

### Supplementary Table 8: Animals information

| Animal ID | Mamu A01 Status | Gender |
| --- | --- | --- |
| RAb12 | Positive | Male |
| RAd12 | Positive | Male |
| RAf12 | Positive | Male |
| RCe10 | Positive | Male |
| RCm12 | Positive | Male |
| REe12 | Positive | Male |
| REw12 | Positive | Male |
| RGj12 | Positive | Male |
| RHg12 | Positive | Male |
| RNo12 | Positive | Male |
| RPb12 | Positive | Male |
| RNp11 | Positive | Male |
| RTe12 | Positive | Male |
| RUb11 | Positive | Male |
| RAs11 | Negative | Male |
| RJm11 | Negative | Male |
| RYo11 | Negative | Male |
| RZi11 | Negative | Male |
| RFg21 | Negative | Male |
| RNm20 | Negative | Male |
| ROw20 | Negative | Male |
| RRW20 | Negative | Male |
